# Human-in-the-loop AI approach for large-scale ecotoxicological expansion of adverse outcome pathways

**DOI:** 10.64898/2026.12.16.774554

**Authors:** Shreyes Rajan Madgaonkar, Nikhil Chivukula, Jaisubasri Karthikeyan, Harshini Thangavel, Rohit Bharath Kumar, Shrish Vashishth, Marissa Kosnik, Areejit Samal

## Abstract

Adverse outcome pathways (AOPs) provide a mechanistic framework for understanding chemical toxicity, but linking ecotoxicological data to AOPs at scale remains challenging. Here, we developed an AI-based approach with human-in-the-loop validation to systematically link endpoints relevant to environmental health from the US EPA ECOTOX Knowledgebase and the Comparative Toxicogenomics Database (CTD) to key events (KEs) in AOP-Wiki. Twelve embedding models and TF-IDF were evaluated using curated endpoint-KE associations from published studies, and the top-performing models were used to predict KE associations for unmapped endpoints within ECOTOX and CTD. Following manually screening for biological relevance, the associations were integrated with AOP-Wiki to construct a stressor-AOP (sAOP) network linking 12771 chemicals to 519 AOPs through 8842 endpoints mapped to 1075 KEs, with endpoints spanning 9950 species. For chemicals associated with plastic products or considered potential marine contaminants that were already listed as prototypical stressors in AOP-Wiki, the network identified additional AOP associations. Notably, species information was used to infer taxonomic applicability for several AOPs. The resulting chemical-endpoint-KE-AOP associations and derived AOP networks are made accessible through an interactive web platform, EcoPaNEx (https://cb.imsc.res.in/ecopanex/). Together, the study provides a scalable approach for ecotoxicological expansion of AOPs and facilitates their exploration through an interactive platform.

## 1. Introduction

Anthropogenic chemicals such as pesticides, pharmaceuticals, plastics, and associated chemicals are increasingly found in the environment and can adversely affect biodiversity and ecosystem health,^1–3^ which can further affect human health, consistent with a One Health perspective.^4^ More than 350,000 chemicals have been registered for production and use across countries, with new chemicals regularly introduced to the market.^5^ This expansion of chemical space increases the burden on traditional toxicity testing methods, including both human health and environmental health assessments, which lag because they are slow and expensive.^6^ Moreover, this delay prevents regulatory bodies and other stakeholders from forming appropriate risk assessments and timely management decisions, leaving many chemicals in circulation with poorly characterized ecotoxicological hazards. New approach methodologies (NAMs) can help bridge this gap by providing a faster, more systematic understanding of the adverse effects of these chemicals on ecological species, which is essential to preserving ecosystem health and biodiversity.^6,7^

Among these NAMs, predictive computational approaches using curated databases have emerged to systematically capture ecotoxicological knowledge and support hazard assessment and risk mitigation. The adverse outcome pathway (AOP) framework builds on experimental studies and curated toxicology resources to organize toxicological knowledge into causal sequences of key events (KEs) linking a molecular initiating event to an adverse outcome, supporting mechanistic interpretation of the underlying toxicity.^8^ As AOPs are designed to be modular and stressor-agnostic, they can be applied across different stressors and experimental contexts. Several studies have demonstrated the utility of AOPs for understanding chemical-induced ecotoxicity across various species.^9–11^ However, AOP-Wiki, the largest global repository of AOPs, has limited adherence to Findable, Accessible, Interoperable, and Reusable (FAIR) data sharing principles^12^ and underrepresents ecotoxicologically-relevant pathways, which limits its applicability for environmental health research.

Recent studies^9,13^ have shown that existing AOP-Wiki data can be expanded by linking chemicals to AOPs using resources such as the United States Environmental Protection Agency’s (US EPA) ECOTOX knowledgebase^14^ (https://cfpub.epa.gov/ecotox/) and the Comparative Toxicogenomics Database (CTD)^15^ (https://ctdbase.org), which catalog large volumes of chemical-associated adverse effects curated from the published literature. This approach enables the construction and exploration of large-scale AOP networks to understand the systemic effects of environmental chemicals on ecological species.^13,16^ However, this approach remains underexplored because it typically requires extensive expert curation and validation, which becomes impractical when scaling to larger chemical sets. Aguayo-Orozco *et al.*^17^ demonstrated large-scale chemical-AOP network construction by linking 4960 ToxCast bioactive chemicals to 207 AOPs through assay- and protein-based mapping, primarily for human health applications. The US EPA AOP Database (AOP-DB) takes a resource integration approach, linking genes, pathways, and diseases from different resources to AOPs within AOP-Wiki to provide additional biological context, although these associations are primarily intended for human health.^18^ Other efforts, such as that of Saarimäki *et al.*,^19^ focused on using NLP-based approaches to annotate human-relevant AOPs with gene sets. Moreover, tools have been developed to partially automate the construction of AOPs and AOP networks, such as AOP-Helpfinder^20^, which uses text mining and word co-occurrence in PubMed abstracts to identify potential evidence linking stressors and KEs, rather than leveraging the curated chemical-endpoint associations already available in resources such as ECOTOX and CTD. However, as co-occurrence alone does not confirm a mechanistic or biologically meaningful relationship between a stressor and a KE, such associations require additional validation before they can be reliably applied.

With the rapid advancement of artificial intelligence (AI), information retrieval (IR) has shifted from lexical approaches such as TF-IDF^21^ to text embedding models,^22^ built on transformer-based large language models,^23^ that capture semantic similarity between texts, enabling matching endpoint descriptions to KE descriptions even without shared vocabulary. Thus, using IR-based workflows to link ECOTOX and CTD endpoints to KEs would help explore the ecotoxicologically-relevant mechanisms already cataloged within AOP-Wiki. But as embedding-based similarity alone cannot distinguish a biologically meaningful endpoint-KE association from one that is only semantically similar, predictions from these models still require expert validation.

In this study, we proposed a novel approach that combines AI-based prediction with human-in-the-loop validation to provide endpoint-KE associations at scale using data from ECOTOX and CTD. This approach ensured biological relevance and addressed the scalability limits of manual curation without the reliability issues of fully automated, co-occurrence-based methods. These validated associations were then integrated with AOP-Wiki data to construct a large-scale stressor-AOP network that linked new chemicals to existing AOPs and facilitated construction of chemical-specific AOP networks. The resulting chemical-endpoint-KE-AOP links, along with associated species data were made available through a web platform at https://cb.imsc.res.in/ecopanex/, allowing users to construct and explore combined AOP networks. Additionally, the chemical-endpoint-species information was integrated with the stressor-AOP network to infer the novel taxonomic applicability of AOPs. In sum, this study provides an AI-based approach with human-in-the-loop validation to systematically expand ecotoxicologically-relevant AOP networks, and makes these networks and associations accessible through an interactive platform for the broader ecotoxicology and AOP research community.

## 2. Methods

### 2.1. Compilation and curation of chemical-associated ecotoxicologically-relevant endpoints

The ecotoxicologically-relevant adverse effects associated with chemical exposures have been extensively cataloged in the published literature and made accessible through specialized databases such as the ECOTOX Knowledgebase^14^ (https://cfpub.epa.gov/ecotox/) and the Comparative Toxicogenomics Database^15^ (CTD; https://ctdbase.org/). Previously, these endpoints were integrated with the information in AOP-Wiki to identify ecotoxicologically-relevant toxicity mechanisms associated with petroleum hydrocarbons^13^ and heavy metals.^9,16,24^ In this study, we expand the scope to comprehensively compile all available chemical-associated ecotoxicologically-relevant endpoints from ECOTOX and CTD, and utilize them to identify associated toxicity mechanisms using data within AOP-Wiki.

The ECOTOX Knowledgebase, developed by the US Environmental Protection Agency (EPA), systematically curates ecotoxicology information on environmental chemicals. In this study, 17517 chemical-associated endpoints from ECOTOX were curated (**Table S1**), along with the corresponding chemical information, source literature, and the organism in which each effect was observed (**Supporting Information**).

Furthermore, this study compiled two types of adverse effects data associated with chemicals from CTD: phenotypes indexed by Gene Ontology (GO) identifiers and diseases indexed by Medical Subject Headings (MeSH) identifiers. To keep the data focused on ecotoxicological relevance rather than human or rodent-specific endpoints, terms associated with humans and rodents, namely *Rattus norvegicus* and *Mus musculus*, were filtered out because these species were highly overrepresented in the associated phenotypes, showing endpoints ten times more frequently than other species. This process resulted in 2649 phenotypes (**Table S2; Supporting Information**) and 2661 diseases (**Table S3; Supporting Information**).

### 2.2. Curation of AOP-Wiki data

AOP-Wiki (https://aopwiki.org/) is the largest resource on AOPs and compiles key information on stressor-associated toxicity mechanisms. In this study, the XML file released on 1 January 2026 was retrieved from AOP-Wiki and parsed with a Python script to extract information such as the AOP title, identifier, associated key events (KEs), including molecular initiating events (MIEs) and adverse outcomes (AOs), key event relationships (KERs), prototypical stressors, Organisation for Economic Co-operation and Development (OECD) status, biological applicability information such as taxonomic applicability, and the weight of evidence associated with each KER (**Supporting Information**). This process identified 566 AOPs (**Table S4**), 1561 unique KEs (**Table S5**), and 3051 unique KERs (**Table S6**). AOPs in AOP-Wiki are considered living documents, updated frequently based on available scientific information (https://aopwiki.org/handbooks/6). To assess the quality and completeness of the AOPs, they were checked for the presence of KEs titled ‘unknown’, missing KE or KER information, connected components, and missing designated MIEs and/or AOs (**Supporting Information; Table S4**).

### 2.3. AI-based human-in-the-loop pipeline to map endpoint data with KEs within AOP-Wiki

In previous studies, researchers manually mapped associations between ecological endpoint data from ECOTOX, and phenotypes and diseases from CTD, onto KE data from AOP-Wiki to systematically link chemicals to corresponding AOPs.^9,13,16,24^ However, this manual mapping strategy is time-consuming and becomes increasingly complex as the number of associations increases. Therefore, in this study, we devised an AI-based information retrieval (IR) strategy with human-in-the-loop validation, using textual descriptions of ECOTOX endpoints, CTD phenotypes, and CTD diseases, as queries to retrieve relevant KEs from AOP-Wiki, which human reviewers subsequently verified.

Twelve pre-trained transformer-based models, namely, bge-large-en-v1.5 (BGE), BioBERT-mnli-snli-scinli-scitail-mednli-stsb (BioBERT), BioLORD-2023 (BioLORD), e5-large-v2 (E5), gte-large (GTE), instructor-xl (Instructor XL), jina-embeddings-v2-base-en (Jina), MedEmbed-large-v0.1 (MedEmbed), multi-qa-MiniLM-L6-cos-v1 (MiniLM), nomic-embed-text-v1 (NOMIC), PubMedBERT-mnli-snli-scinli-scitail-mednli-stsb (PubMedBERT), and scibert_scivocab_uncased (SciBERT), were accessed from Hugging Face (https://huggingface.co/) (**Supporting Information; Table S7**). Models were shortlisted from the Hugging Face model repository based on their classification under the ‘sentence-transformers’ library and ‘Sentence Similarity’ task, thereby restricting the candidate set to pre-trained models for sentence-level representation and similarity-based comparison with manageable computational requirements. The shortlisted models were then used to generate embeddings for both the endpoint queries and KE information, and cosine similarity with a threshold of 0.5 was used to quantify their semantic similarity (**Supporting Information**). The threshold was set as the minimum required confidence level for proceeding with manual validation. In addition, term frequency-inverse document frequency (TF-IDF),^21^ a conventional term-weighting approach, was used as a baseline for comparison with the embedding models. A top-k cutoff for each model was set to 10 (top-10) after evaluating model performance at five k values (1, 3, 5, 7, and 10), as it was found to offer a favorable balance between coverage and ranking quality (**Supporting Information**). Next, to identify the best approach for each endpoint type, we curated previously mapped endpoint-KE associations from published literature (**Table S8**) and computed standard IR metrics such as Normalized Discounted Cumulative Gain (NDCG), Mean Reciprocal Rank (MRR), Hit Rate, Precision, Recall, and Coverage, using k=10 for each model (**Supporting Information**).

Because NDCG@k=10 accounts for both relevance and rank position, and has been used as the primary metric for comparing IR systems in previous studies,^25,26^ it was selected as the primary criterion for model comparison. Next, the NDCG@k=10 scores were bootstrapped over 1000 iterations, from which the mean, standard deviation, and 95% confidence interval were calculated for each model. Subsequently, statistical differences in mean NDCG@k=10 across the 13 models were assessed using Friedman’s test with Nemenyi’s post hoc test^27^ applied to identify pairwise differences between models. The model(s) with the highest, statistically indistinguishable top-ranked mean NDCG@k=10 was then utilized for downstream prediction of top 10 endpoint-KE associations.

Finally, these predicted endpoint-KE associations were manually screened and verified for biological relevance. For ECOTOX endpoints, an association was considered relevant when the KE description represented the same biological process measured by the endpoint and the direction of the KE was consistent with the endpoint trend (**Supporting Information**). In cases where the endpoint trend was reported as ‘Not reported’ or ‘Not coded’, the corresponding reference article was examined to determine whether the direction of the biological process could be established. Endpoints with the trend ‘No effect’ were excluded from mapping. For CTD Phenotype endpoints, relevance was assessed based on whether the associated GO terms described a biological process closely related to the KE. Similarly, for CTD Disease endpoints, relevance was assessed based on whether the closest matching MeSH term corresponded to the KE, particularly the adverse outcome (AO). Species similarity was not used as a criterion for relevance screening due to the incomplete nature of the taxonomic applicability data in AOP-Wiki.

The code used for model training and selection, bootstrap analysis, and statistical testing, along with the input files, raw predictions, and manually verified predictions, is available in the GitHub repository associated with the study (https://github.com/asamallab/ECOPaNEx).

### 2.4. Construction of ecotoxicologically-relevant AOP networks

Stressor-AOP networks, constructed by linking stressors and AOPs, provide a broad perspective on stressor impacts across diverse biological processes.^17,28^ In this study, the verified endpoint-to-KE mappings were integrated with chemical-endpoint data from ECOTOX and CTD, as well as KE-AOP data from AOP-Wiki, to construct a chemical-endpoint-KE-AOP association network. This network was then used to link chemicals to their corresponding AOPs and construct stressor-AOP networks.. Based on previous studies,^13,16,28^ the stressor-AOP associations were characterized based on coverage score, denoting the fraction of KEs within an AOP that the chemical is associated with, and level of relevance, denoting the kind of KEs associated with the chemical (**Supporting Information**).

The chemicals were further classified into different categories, based on their environmental presence, such as chemicals present in plastics, pesticides, chemicals used in aquaculture, potential marine contaminants, petroleum hydrocarbons, forever chemicals such as PFAS, and persistent organic pollutants (**Table S9**). The chemicals were also classified by their presence in regulatory lists, such as the US EPA priority pollutant list, and European Union regulations such as the SVHC list, the REACH restriction list, the endocrine disruptor assessment list, and the PBT assessment list (**Table S9**). It should be noted that the absence of the chemicals in regulatory lists is restricted to the lists curated in this study and does not indicate a lack of regulatory coverage for the chemicals overall.

### 2.5. Inferring taxonomic applicability of ecotoxicologically-relevant AOPs

The taxonomic domain of applicability of an AOP defines the range of species across which it is conserved, thereby supporting regulatory decision-making for untested species.^29^ Previously, species-level information obtained from heavy metal-associated evidence was used to infer novel taxonomic applicability for AOPs that lacked it.^30^ Similarly, in this study, the species information associated with chemical-endpoint associations in ECOTOX and CTD was used to assess taxonomic applicability of AOPs (**Supporting Information**). Briefly, unique species were first identified from ECOTOX and CTD, and were further categorized into 15 species groups provided by ECOTOX (**Figure S4; Supporting Information**). These were then integrated with the existing endpoint-KE mappings using shared chemical-endpoint associations, and species and species group information was mapped to the KEs through the shared endpoints. The taxonomic coverage based on species or species groups was computed as the ratio of KEs within an AOP having these associations to the total number of KEs in that AOP. The resulting taxonomic coverage was used to infer the potential taxonomic applicability of AOPs based on this evidence. Given that the taxonomic applicability information associated with AOPs within AOP-Wiki is provided as non-standardized taxonomic terms, they were manually assigned to one of these 15 species groups to enable comparison (**Table S4**).

### 2.6. Case study

To demonstrate how the AI-based human-in-the-loop approach for mapping endpoints to KEs expands the AOPs associated with prototypical stressors in AOP-Wiki, two chemical lists were utilized: chemicals found in plastics (PlastChemDB)^31^ and potential marine contaminants from the European Union Joint Research Centre (JRC) list.^32^ These chemicals were selected based on their relevance to current regulations and their potential hazard to ecological species. First, the sAOP network was filtered to retain only associations with Level 5 relevance and a coverage score ≥ 0.6. The filtered network was then used to extract subnetworks for each chemical list based on CASRNs. Chemicals in each subnetwork were checked against the prototypical stressors listed in AOP-Wiki, and those not identified as prototypical stressors were excluded. For the remaining chemicals, AOPs in which they were listed as prototypical stressors in AOP-Wiki and AOPs identified through the filtered sAOP network were retrieved. Finally, chemicals were grouped according to their presence in both lists, PlastChemDB only, or marine contaminants only.

The overlap between the AOPs listed for each chemical as prototypical stressors in AOP-Wiki and those identified through the filtered sAOP network was quantified using the Jaccard dissimilarity, defined as 1-∣M∩E∣/∣M∪E∣, where M and E denote the respective AOP sets. A value of 1 indicates no shared AOPs. Further, the chemicals were assigned high production volume (HPV) status, defined as production in quantities above 1000 tonnes per year according to the OECD and above 500 tonnes per year according to the US EPA,^33^ which was determined by matching CASRNs against a combined list of 5500 chemicals obtained from the Organisation for Economic Co-operation and Development (OECD) High Production Volume (OECD HPV) chemical list (https://hpvchemicals.oecd.org/ui/Search.aspx) and the United States High Production Volume (USHPV) chemical list (https://comptox.epa.gov/dashboard/chemical-lists/EPAHPV).

### 2.7. Implementation of web platform

The data are then compiled and made accessible through an interactive and openly accessible web platform, ECOPaNEx (**E**cotoxicology-relevant **C**hemical-associated Adverse **O**utcome **Pa**thway **N**etwork **Ex**plorer), to explore the identified associations. This web platform catalogs the chemicals, their classification and presence in chemical lists, associated endpoints, mapped KEs, and mapped AOPs, along with the associated species data (**Figure S6**). The platform allows users to browse data associated with the sAOP network, as well as species data, including species–chemical–endpoint associations (**Figure S7**). The platform also provides an interface to construct and explore different AOP networks, such as the stressor-AOP network (a bipartite network where stressors are linked to an AOP through associated KEs) (**Figure S8a**), undirected AOP network (a network where two AOPs are linked if they share at least one KE) (**Figure S8b**),^28^ and directed AOP network (a network where KEs are linked by directional relationships, i.e., KERs, from multiple AOPs) (**Figure S8c**).^28^ The platform includes filters that allow users to customize network construction. The network viewer also visualizes chemical-endpoint-KE-AOP associations through a knowledge graph (**Figure S8d**). The online web platform was developed using JavaScript, HTML, PHP, CSS, and CytoscapeJS, and runs on Debian OS (**Supporting Information**). The platform is openly accessible for further research at https://cb.imsc.res.in/ecopanex/.

## 3. Results and Discussion

### 3.1. A novel AI-based human-in-the-loop pipeline for linking ecotoxicological endpoints to Key Events within AOP-Wiki

Chemical-associated ecotoxicological adverse effects are recorded independently in resources such as ECOTOX and the Comparative Toxicogenomics Database (CTD), and integrating them with the adverse outcome pathway (AOP) framework enables exploration of the underlying toxicity mechanisms. In this study, we devised a novel AI-based information retrieval (IR) pipeline with human-in-the-loop validation to systematically associate ecotoxicological endpoints, namely, ECOTOX endpoints, CTD phenotypes, and CTD diseases with Key Events (KEs) in AOP-Wiki and explore their ecotoxicologically-relevant toxicity mechanisms (Methods; **Figure 1**).

**Figure 1:**
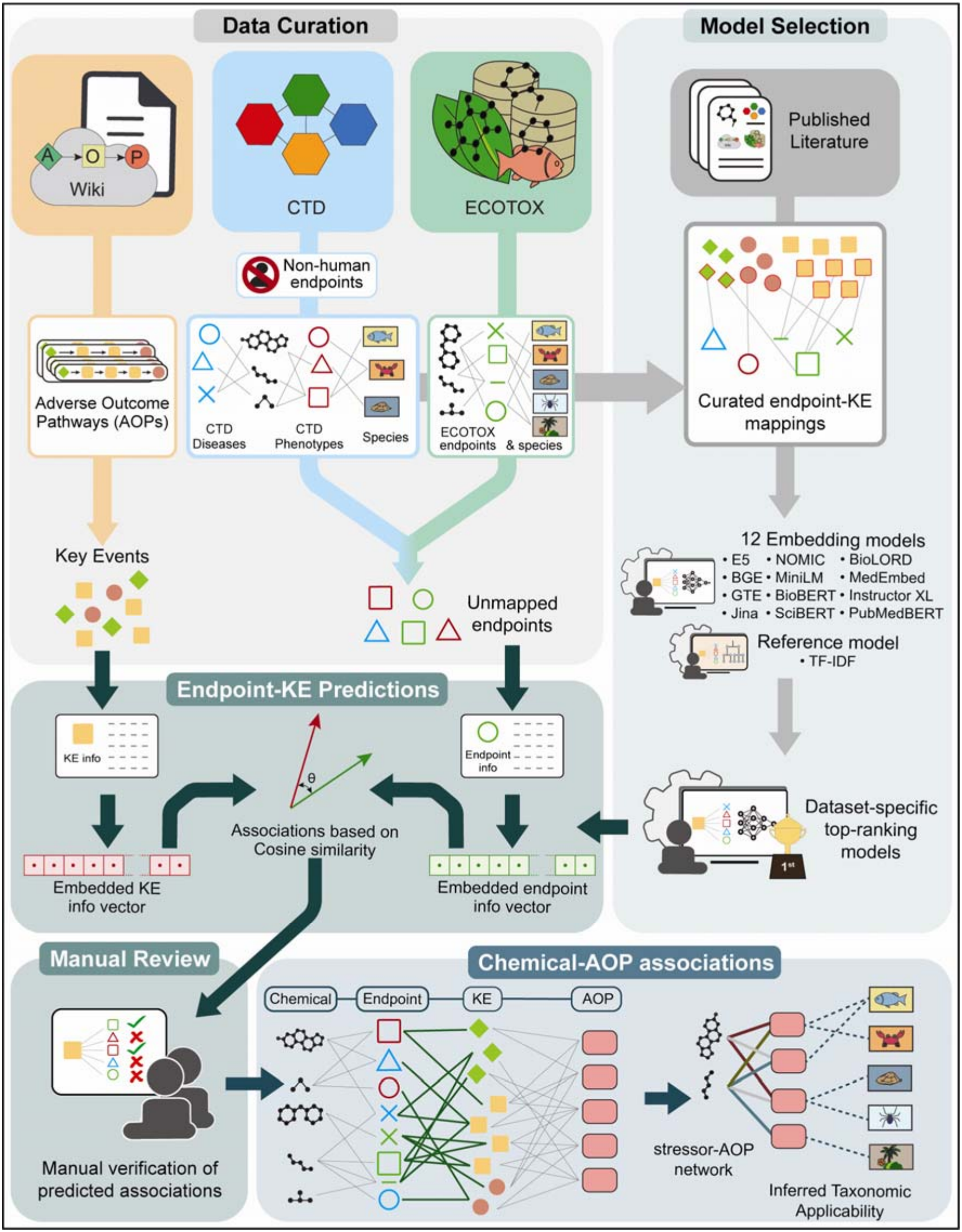
Workflow depicting an AI-assisted human-in-the-loop pipeline to link chemicals with ecotoxicologically-relevant AOPs within AOP-Wiki.

#### 3.1.1. Model comparison and selection

Several embedding models are available, and their performance can differ depending on the underlying text being matched. In this study, 13 different models were compared on their ability to recover previously mapped endpoint-KE associations and were evaluated based on the NDCG@k=10 values (Methods**; Supporting Information**). It was observed that performance varied by dataset and model, with no single model performing best across the ECOTOX, CTD Phenotype, and CTD Disease datasets. E5 was the top-ranking model for the ECOTOX dataset, achieving the highest NDCG@k=10 (0.534), MRR (0.482), and Recall (0.765) compared to other models (**Table S10**). In the case of the CTD Phenotype and CTD Disease datasets, NOMIC was the top-ranking model with NDCG@k=10 values of 0.689 (**Table S11**) and 0.507 (**Table S12**), respectively. The corresponding MRR and recall values were also the highest among other models (**Tables S11-S12**). In addition, a label randomization test on these models showed an observable reduction in their metrics (**Supporting Information**; **Table S13**), indicating that the models relied on true endpoint-KE associations rather than spurious patterns. Furthermore, a Friedman test followed by Nemenyi’s post hoc analysis (Methods; **Supporting Information**) showed that the best-performing model for each dataset differed significantly from the remaining models (**Table S14-S15; Figure 2**). These models, namely, E5 and NOMIC, were therefore used to predict KEs for unmapped endpoints, with E5 applied to the ECOTOX dataset and NOMIC applied to the CTD Phenotype and CTD Disease datasets.

**Figure 2:**
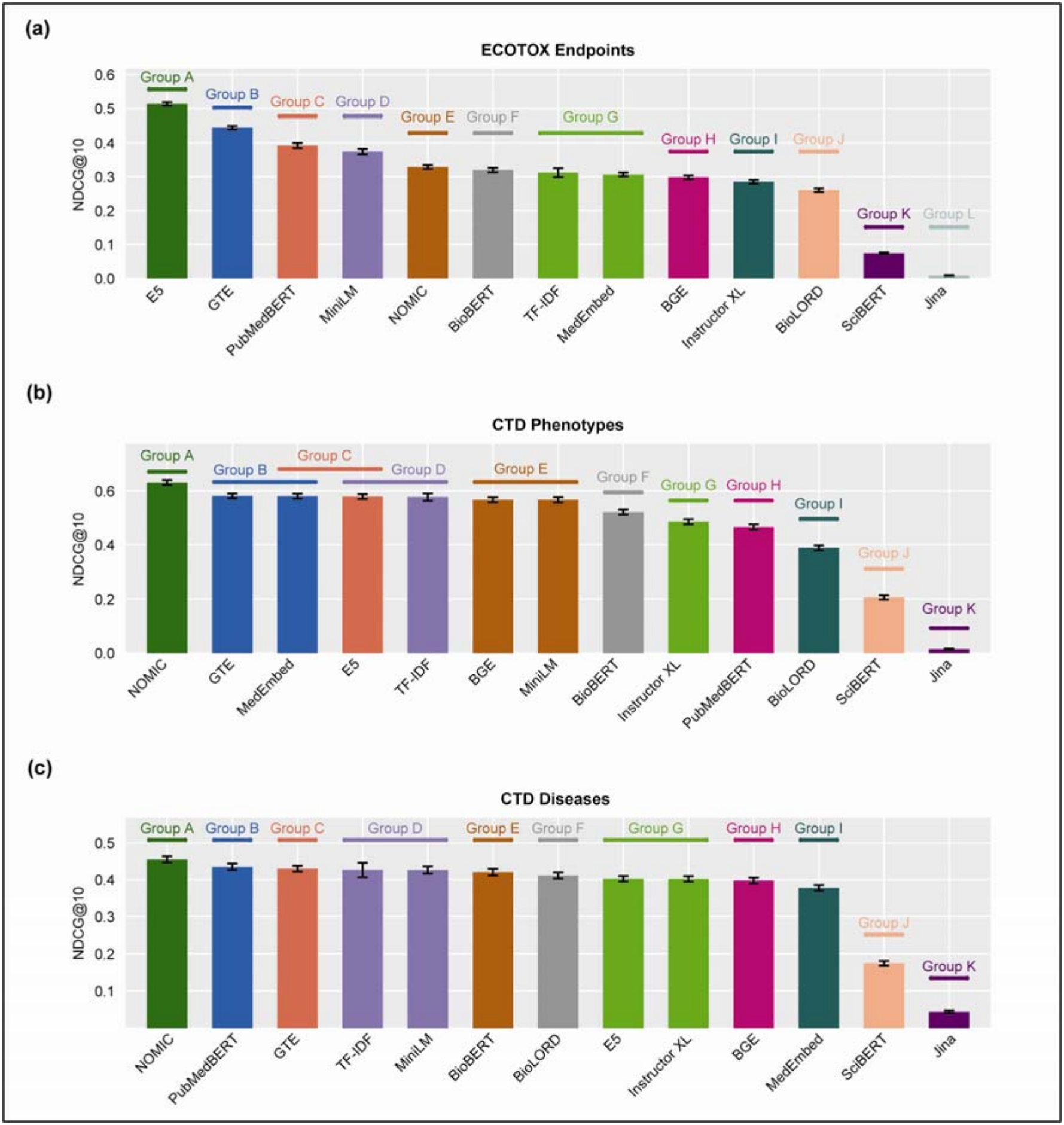
Retrieval performance of 13 models for (a) ECOTOX endpoints, (b) CTD Phenotypes, and (c) CTD Diseases. In each panel, bars represent the mean NDCG@10 for the corresponding information retrieval (IR) model, and error bars indicate the standard deviation. For each dataset, a Friedman test was used to test for an overall difference across models, followed by Nemenyi post-hoc pairwise comparisons. Bar color and group labels indicate maximal groups of models, sets in which every pairwise comparison is non-significant (p > 0.05). Group A denotes the group containing the best-performing model on each dataset.

#### 3.1.2. Manual review of predicted endpoint-KE associations

The top-ranking models from each dataset were used to predict the top 10 associated KEs for each endpoint, rather than requiring each endpoint to be manually compared against all 1561 KEs cataloged in AOP-Wiki. This reduced the number of endpoint-KE pairs requiring manual review by ∼156-fold per endpoint (from 1561 to 10 candidate KEs), markedly reducing the manual review workload required for verification. Retrieving multiple candidates was intended to increase the likelihood of capturing relevant KEs, since not all top-ranked predictions were expected to be biologically relevant. The predictions therefore prioritized candidates for manual review rather than establishing final endpoint-KE associations. Of the 169600 predicted associations obtained for 16960 ECOTOX endpoints, 7690 associations were validated by confirming a shared biological process between the endpoint and the KE (Methods), linking 6859 endpoints to 560 KEs (**Table S16**). For the CTD Phenotype dataset, of the 23544 predicted associations, 740 were verified as relevant, linking 422 phenotypes with 416 KEs (**Table S16**). For the CTD Disease dataset, of the 15670 predicted associations, 910 were found relevant, linking 587 diseases with 277 KEs (**Table S16**). In terms of endpoint coverage, at least one KE was mapped to 6859 of 16960 ECOTOX endpoints (40.4%), 422 of 2649 CTD phenotypes (15.9%), and 587 of 2661 CTD diseases (22.1%). This process demonstrates the importance of manual review in ensuring that only biologically relevant associations are retained.

Among the ECOTOX endpoints, the endpoint “COX2|Decreasing” was associated with the maximum number of KEs (8 KEs), while the KE “Altered, Gene Expression” (KE:1239) was associated with the maximum number of endpoints (5925 endpoints) (**Table S16**). Because the KE “Altered, Gene Expression” (KE:1239) is broadly defined, it captured most endpoints in ECOTOX related to changes in expression of different genes. The KE “Accumulation, Fatty acid” (KE:327) is the next highest connected KE, with 82 associated endpoints (**Table S16**). For CTD phenotypes, phenotype “behavior” (GO:0007610) was associated with the maximum number of KEs (10 KEs), while KE “Altered, Reproductive behaviour” (KE:363) was associated with the maximum number of phenotypes (12 phenotypes) (**Table S16**). Similarly, the disease “Chromosome Disorders” (MESH:D025063) was associated with the most KEs (10), while the KE “Neurological disorder” (KE:2150) was associated with the most diseases (61 diseases) (**Table S16**). These results indicate that, despite selecting the best-performing models, gaps remain in the KE vocabulary within AOP-Wiki that do not capture the full range of ecotoxicologically-relevant endpoints.

### 3.2. Large-scale stressor-AOP network to explore the ecotoxicologically-relevant toxicity mechanisms

The endpoint-KE mappings were integrated with the chemical information to identify the relevant KEs associated with chemical-associated adverse effects. It was observed that chemicals were indexed by Chemical Abstracts Service Registry Number (CASRN) in ECOTOX, while in CTD they were primarily indexed by MeSH identifiers, some of which were also mapped to CASRN. For each database, only chemicals with an available CASRN were retained, thereby excluding entries without a standardized chemical identifier and ensuring consistent chemical identification across the two databases. This ensured data accuracy by avoiding duplicates across the two databases and removing non-standard entries. The chemicals meeting this criterion were subsequently integrated with the AOP data based on their associated KE information to build a comprehensive stressor-AOP (sAOP) network, in which each link was further categorized by coverage score and level of relevance (**Supporting Information**). This integration identified 12771 chemicals, 8842 associated endpoints, 1075 KEs, and 519 AOPs. **Table S17** catalogs the chemical and associated information.

Within the sAOP network, chemicals were grouped into eight categories, and most were not currently regulated under the regulations compiled in this study (**Figure 3a**). The endpoint-KE mappings were distributed across ECOTOX, CTD Phenotype, and CTD Disease, with 57 KEs common to all three sources (**Figure 3b**). 8483 chemicals were associated with KEs in AOP-Wiki through endpoints from ECOTOX alone, indicating that ECOTOX contributed the majority of chemical-KE associations, while 696 chemicals were associated with KEs through all three sources (**Figure 3c**). The chemical categories were further linked to the species groups through the associated endpoints. Chemicals from six of the nine categories were associated with endpoint evidence across all 15 species groups, while PFAS, PHs, and POPs were associated with 14 species groups, with no endpoint evidence for the species group ‘Moss, Hornworts’ (**Figure 3d**). Within the sAOP network, the chemical-AOP associations were further classified based on the coverage score and level of relevance (**Supporting Information**). 12079 chemicals were associated with 499 AOPs with Level 1 relevance, indicating that only intermediate KEs were captured for these chemicals (**Table S17**). 11720 chemicals were associated with 426 AOPs with Level 2 relevance, indicating that their adverse outcomes were captured, and 2506 chemicals were associated with 291 AOPs with Level 3 relevance, indicating that only their molecular interactions were associated (**Table S17**). 358 chemicals were associated with 27 AOPs with Level 4 relevance, indicating that both molecular interactions and adverse outcomes were captured, but a connected toxicity mechanism was incomplete (**Table S17**). Finally, 1055 chemicals were associated with 168 AOPs with Level 5 relevance, denoting that their complete toxicity mechanism between molecular interaction and adverse outcome was connected (**Table S17**).

**Figure 3:**
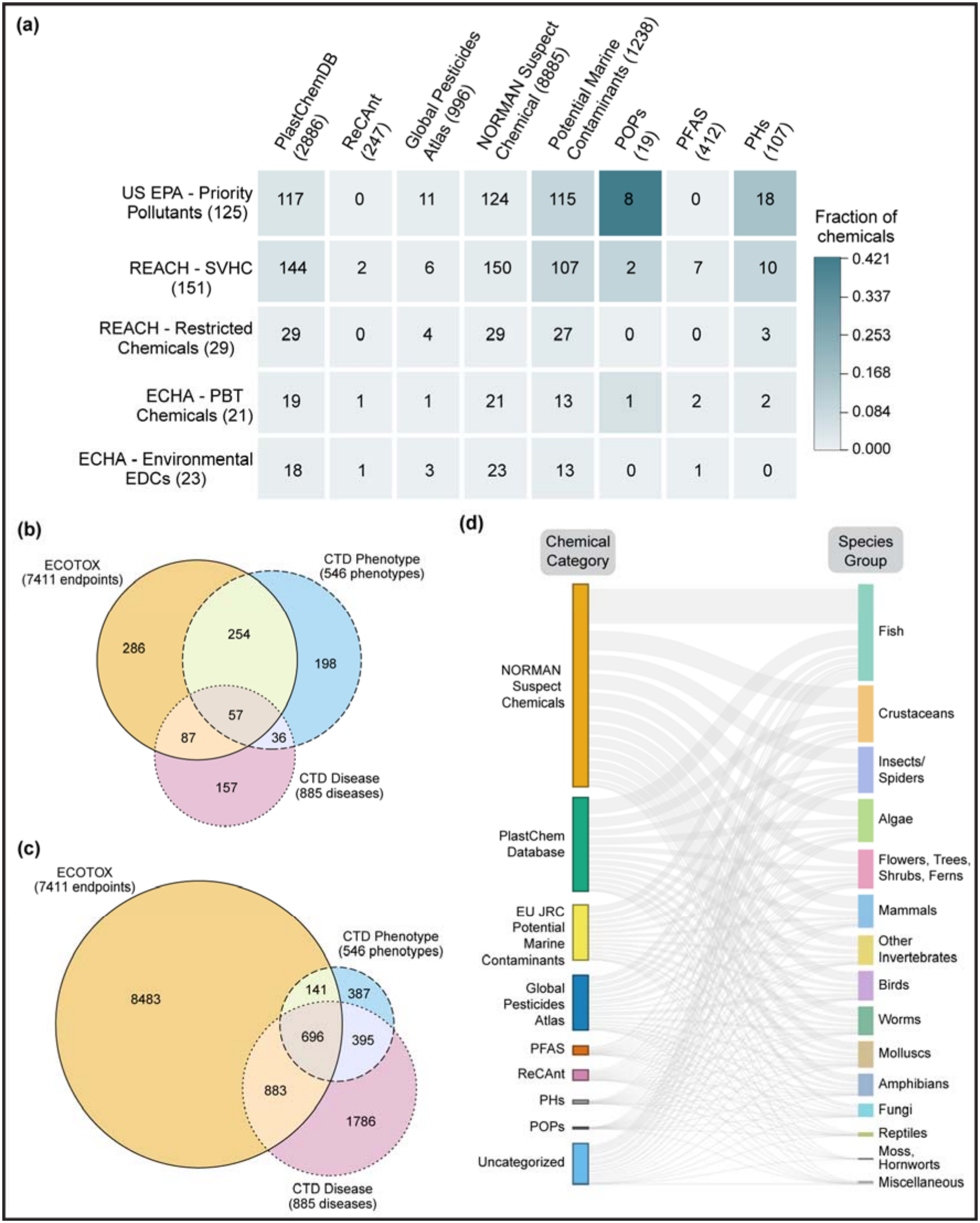
Overview of the chemicals and their endpoint-based associations with KEs and species groups in the sAOP network. (a) Heatmap showing the presence of chemicals from each chemical category in the regulatory lists compiled in this study. The number in each cell denotes the number of chemicals, and the color denotes the fraction of chemicals within the chemical category. The total number of chemicals in each category and regulatory list is given in parentheses. (b) Venn diagram showing the number of KEs mapped from ECOTOX endpoints, CTD Phenotypes, and CTD Diseases. (c) Venn diagram showing the number of chemicals associated with KEs through ECOTOX endpoints, CTD Phenotypes, and CTD Diseases. (d) Sankey plot linking the chemical categories to the species groups based on the associated endpoints.

Among Level 5 associations with a coverage score ≥ 0.6, 481 chemicals were associated with 98 AOPs, indicating that more than 60% of the key events in these AOPs were supported by chemical-specific endpoint evidence (**Table S17**). The top six AOPs, namely, AOP:312 (“Acetylcholinesterase Inhibition leading to Acute Mortality via Impaired Coordination & Movement”), AOP:330 (“Excessive reactive oxygen species production leading to mortality (4)”), AOP:329 (“Excessive reactive oxygen species production leading to mortality (3)”), AOP:505 (“Reactive Oxygen Species (ROS) formation leads to cancer via inflammation pathway”), AOP:513 (“Reactive Oxygen (ROS) formation leads to cancer via Peroxisome proliferation-activated receptor (PPAR) pathway”), and AOP:327 (“Excessive reactive oxygen species production leading to mortality (1)”), were each associated with at least 100 chemicals. Bisphenol A (CASRN: 80-05-7) was associated with the highest number of AOPs (61), followed by perfluorooctanoic acid (CASRN: 335-67-1) (40 AOPs) and diethylhexyl phthalate (CASRN: 117-81-7) (38 AOPs), likely reflecting the extensive study of these chemicals and their associations with multiple endpoints. For Level 5 associations with a coverage score of 1, 52 chemicals were linked to 38 AOPs (**Table S17**). The top four AOPs, namely, AOP:329 (“Excessive reactive oxygen species production leading to mortality (3)”), AOP:264 (“Uncoupling of oxidative phosphorylation leading to growth inhibition via ATP depletion associated cell death”), AOP:263 (“Uncoupling of oxidative phosphorylation leading to growth inhibition via decreased cell proliferation”), and AOP:30 (“Estrogen receptor antagonism leading to reproductive dysfunction”), were each associated with at least 10 chemicals. Only two chemicals, namely, bisphenol A (CASRN: 80-05-7) and perfluorooctanoic acid (CASRN: 335-67-1), were associated with at least 10 AOPs, with 26 and 10 AOPs, respectively. Overall, among the top chemicals across both coverage thresholds, bisphenol A and perfluorooctanoic acid remained associated with multiple AOPs even at a coverage score of 1, whereas diethylhexyl phthalate showed broader associations only at the lower coverage score threshold.

This large-scale AOP network is made available through the associated openly accessible interactive web platform ECOPaNEx (https://cb.imsc.res.in/ecopanex/) (**Supporting Information; Figure S6-S8**). The platform allows for exploration of data associated with the chemicals, endpoints, KEs, and AOPs. It also allows construction and visualization of chemical-specific AOP networks for up to five chemicals (**Figure S6-S8**).

### 3.3. Inferred novel taxonomic applicability for AOPs

To infer the potential taxonomic applicability of AOPs, the species information associated with the chemical-endpoint associations was first obtained from ECOTOX and CTD, resulting in 9950 unique species, which were categorized into 15 species groups (**Table S18**; **Figure S4**). Species group ‘Insects/Spiders’ had the most species (2478), followed by ‘Flowers, Trees, Shrubs, Ferns’ (2106). It was observed that 8444 of the 9950 species had both genus and species information available, and only these species were utilized to infer species-level taxonomic applicability. Based on the existing taxonomic applicability of AOPs in AOP-Wiki, it was observed that 326 of the 566 AOPs contained taxonomic applicability information based on 182 taxonomic terms, which were manually assigned to 14 species groups, including ‘Human’ (**Table S4**). Among these 326 AOPs, 297 were observed to be associated with at least one of the non-human species groups (**Table S4**; **Figure S5**). It was also observed that none of the AOPs were applicable to the species groups ‘Reptiles’ or ‘Moss, Hornworts’.

Next, the chemical-endpoint-species and species group associations were integrated with the Level 5 chemical-AOP associations with a coverage score ≥ 0.6, comprising 481 chemicals associated with 98 AOPs (Table S17). Thereafter, the taxonomic coverage based on species (**Table S19**) and species groups (**Table S20**) was computed for these 98 AOPs. It was observed that 4558 species had a non-zero taxonomic coverage based on species across at least one of the 98 AOPs (**Table S19**), while based on taxonomic applicability information in AOP-Wiki, 64 of these 98 AOPs were associated with 59 taxonomic terms. Among these 98 AOPs, 20 AOPs had taxonomic coverage of 1 for *Danio rerio* (zebrafish), likely reflecting the extensive ecotoxicological testing of this species. Of these 20 AOPs associated with zebrafish, 7 were previously annotated as applicable to zebrafish in AOP-Wiki, and 2 were annotated only at the broader level of fish. The remaining 11 AOPs lacked this annotation, of which 6 had no taxonomic applicability information in AOP-Wiki, indicating an expansion of taxonomic applicability inference for these AOPs.

Similarly, all 15 species groups had a non-zero taxonomic coverage based on species group across at least one of the 98 AOPs (**Table S20**). Among these 98 AOPs, 29 AOPs had a taxonomic coverage of 1 based on at least one of the species groups, denoting that all the KEs in these AOPs were supported by endpoint evidence for these groups (**Figure 4**). The species group ‘Fish’ had a coverage of 1 across the highest number of AOPs, with 27 of 29 AOPs. Of these 29 AOPs, only 20 had taxonomic applicability information in AOP-Wiki (**Table S4**), which was manually grouped into the corresponding species groups for comparison (**Figure 4**). For 12 of these 20 AOPs, the taxonomic coverage computed in this study captured at least one of the species groups annotated in AOP-Wiki with a coverage of 1, and for 7 of them, our analysis further extended to additional groups, indicating an expansion of taxonomic applicability for these AOPs (**Figure 4**). For the other 5 AOPs, only the annotated group ‘Fish’ had a coverage of 1, indicating that the taxonomic coverage was consistent with the taxonomic applicability in AOP-Wiki (**Figure 4**). For the remaining 8 AOPs, in which none of the annotated groups had a taxonomic coverage of 1 based on species groups, the computed coverage was generally high (ranging between 0.60 and 0.86), except for ‘Crustaceans’ in 2 AOPs (AOP:336 and AOP:337) and ‘Mammals’ in AOP:504, where it was below 0.5, denoting limited evidence for these groups in the respective AOPs (**Figure 4**). The remaining 9 AOPs had no taxonomic applicability information in AOP-Wiki, indicating that the taxonomic applicability was newly inferred for these AOPs. Notably, it was observed that AOP:339 titled ‘Excessive reactive oxygen species production leading to mortality (4)’ had a taxonomic coverage of 1 across the maximum number of species groups (7), among which only ‘Crustaceans’ was documented within AOP-Wiki (**Figure 4**). Moreover, of these 29 AOPs, 7 were endorsed in AOP-Wiki. Overall, novel or expanded taxonomic applicability was inferred for 16 of the 29 AOPs, indicating that the chemical-associated evidence from our analysis extended the potential taxonomic applicability of these AOPs beyond AOP-Wiki. It should be noted that these represent an inferred, not an established, taxonomic applicability, and targeted studies are required to substantiate the AOP in specific species or species groups.

**Figure 4:**
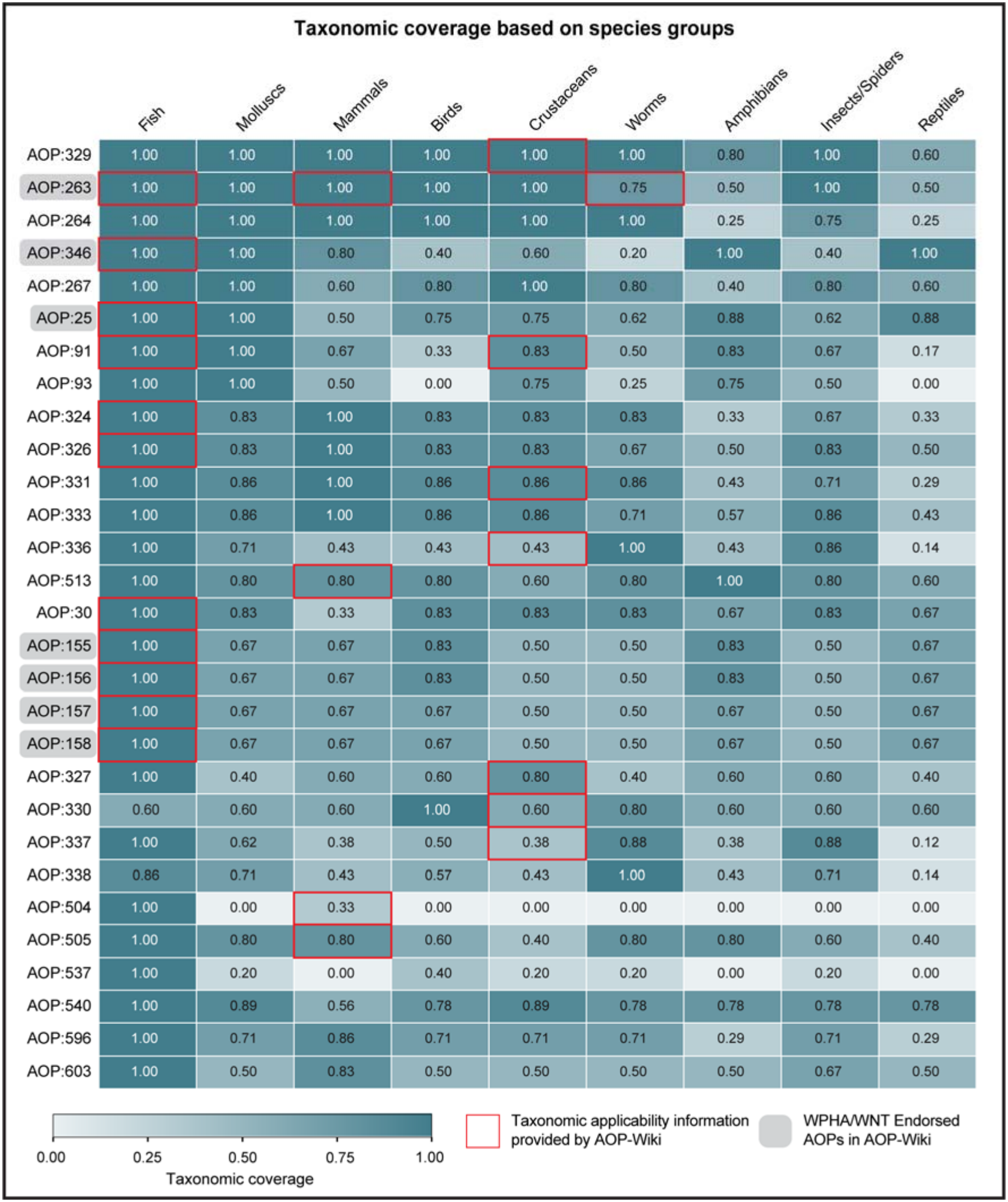
Heatmap showing the taxonomic coverage of 29 AOPs across 9 species groups, where each AOP has a coverage of 1 for at least one group. Red boxes denote the taxonomic applicability information provided in AOP-Wiki, and grey-highlighted AOPs denote the endorsed AOPs in AOP-Wiki. The taxonomic applicability information in AOP-Wiki for AOP:263 (“Flowers, Trees, Shrubs, Ferns”, coverage of 0.75) and AOP:91 (“Other Invertebrates”, coverage of 0.83) corresponds to species groups that are not shown in the heatmap.

### 3.4. Expansion of AOP coverage for PlastChemDB and EU JRC marine contaminants annotated in AOP-Wiki

To assess the expansion of AOP coverage for chemicals already annotated in AOP-Wiki as prototypical stressors, associations in the constructed sAOP network with Level 5 relevance and a coverage score ≥ 0.6 were considered, yielding 481 chemicals associated with 98 AOPs. When filtered to include PlastChemDB chemicals and marine contaminants, the corresponding networks were found to be linked to 250 and 209 chemicals, respectively, and to 89 AOPs each. Comparison with AOP-Wiki showed that 41 PlastChemDB chemicals and 44 marine contaminants were already listed as prototypical stressors and were associated with 78 and 74 AOPs, respectively. The overlap between the two chemical lists comprised 30 chemicals associated with 72 AOPs. Overall, the union consisted of 55 unique chemicals, including 30 shared by both lists, 11 exclusive to PlastChemDB, and 14 exclusive to the marine contaminants list, linked to 80 AOPs (**Table S21**).

The sAOP-derived associations revealed substantial potential for expanding AOP coverage beyond the associations already documented in AOP-Wiki (**Figure 5**). Of the 55 chemicals present in PlastChemDB and the marine contaminants list, 53 had a Jaccard dissimilarity of 1 between their mapped AOPs in the sAOP network and the AOPs in which they were already listed as prototypical stressors in AOP-Wiki (**Table S21**). This indicates that the mapped associations represent a distinct set of chemical-AOP links relative to the existing stressor annotations in AOP-Wiki, demonstrating the potential of the proposed AI-based approach with human-in-the-loop validation to expand AOP coverage by systematically integrating ecotoxicological evidence with existing AOP knowledge. The exceptions were estradiol (CASRN: 50-28-2) and hydrogen peroxide (CASRN: 7722-84-1), each of which shared one AOP between the sets. Among chemicals present in both lists, bisphenol A (CASRN: 80-05-7) was associated with 61 AOPs not previously linked to it in AOP-Wiki, followed by diethylhexyl phthalate (CASRN: 117-81-7) and chlorpyrifos (CASRN: 2921-88-2), with 38 and 31 additional AOPs, respectively (**Table S21**). Among chemicals exclusive to PlastChemDB, perfluorooctane sulfonic acid (CASRN: 1763-23-1) was associated with the highest number of additional AOPs (36), whereas clofibrate (CASRN: 637-07-0) had the highest number among marine contaminants (7). Further, of the 55 chemicals, 30 were classified as high production volume (HPV) chemicals (**Figure 5; Table S21**). Among these, bisphenol A had the highest number of additional AOP associations (61), followed by diethylhexyl phthalate (38), chlorpyrifos (31), atrazine (CASRN: 1912-24-9) (30), and cadmium (CASRN: 7440-43-9) (24).

**Figure 5:**
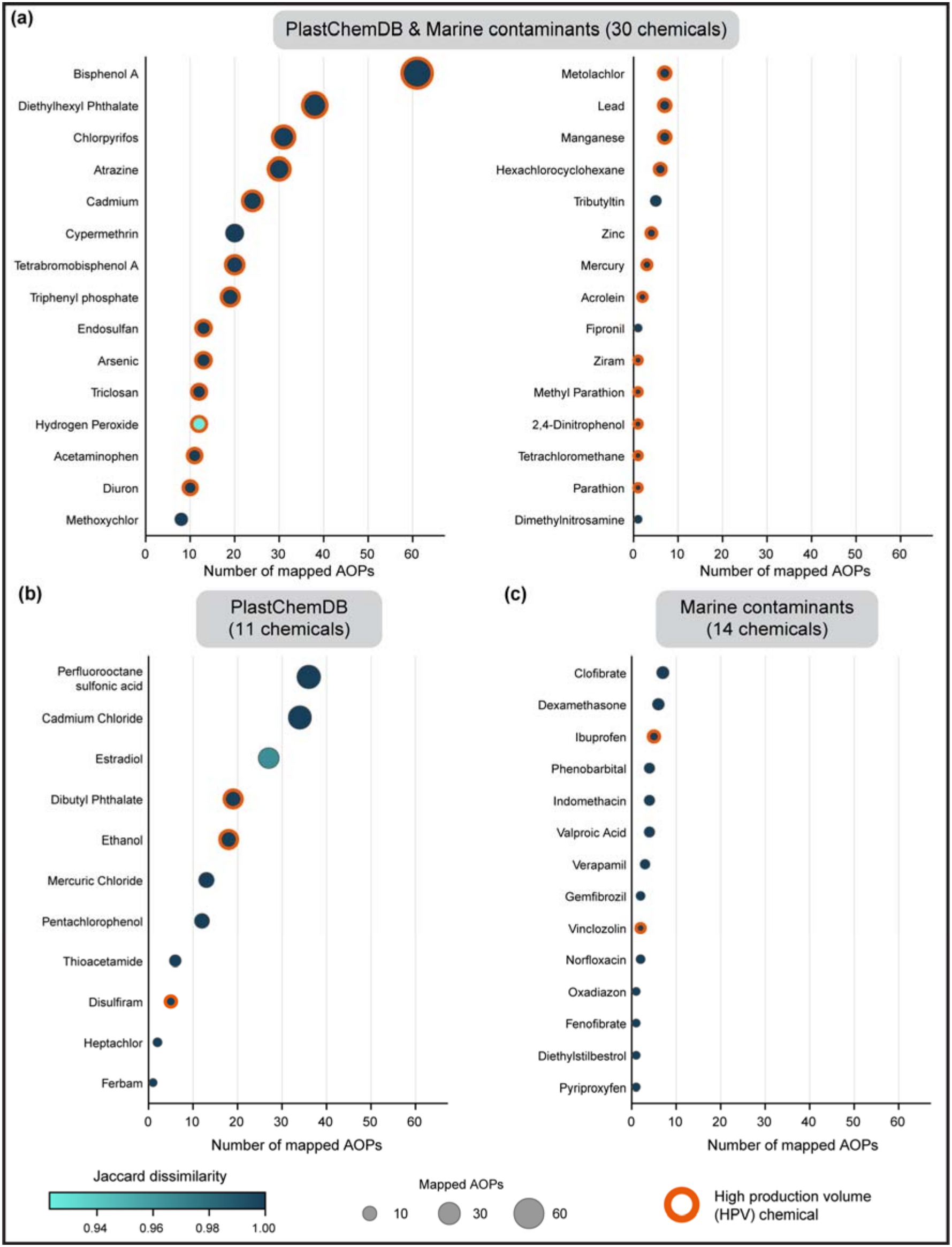
Expansion of AOP coverage for PlastChemDB chemicals and JRC potential marine contaminants annotated as prototypical stressors in AOP-Wiki. Each dot represents one chemical, grouped by list membership: (a) present in both lists (n = 30, top), (b) present in PlastChemDB only (n = 11, bottom left), and (c) present in marine contaminants only (n = 14, bottom right). The position and size of each dot indicate the number of AOPs mapped to the chemical through the sAOP network (Level 5, CS ≥ 0.6). Dot color shows the Jaccard dissimilarity between the mapped AOPs and the AOPs annotated to the chemical in AOP-Wiki, where a value of 1 indicates no shared AOPs. Red borders around dots mark high production volume (HPV) chemicals.

## 4. Conclusion

In this study, a novel AI-based approach with human-in-the-loop validation was proposed to link ecotoxicologically-relevant endpoints from ECOTOX and CTD to relevant key events (KEs) within the AOP-Wiki, streamlining the construction of chemical-associated adverse outcome pathway (AOP) networks. To achieve this, 12 embedding models and TF-IDF were compared using curated endpoint-KE associations from previous studies, and the top-ranking models were selected to predict KE associations for 16960, 2448, and 2341 unmapped endpoints from ECOTOX, CTD Phenotype, and CTD Diseases data. The predicted associations were then manually reviewed for biological relevance, and the associations that passed this screening were used to construct a large-scale stressor-AOP (sAOP) network comprising 12771 chemicals, 9950 species, and 519 AOPs, compared to 268 chemicals (identified by CASRN) and 182 taxonomic terms originally associated with these AOPs in AOP-Wiki. Further, the chemicals within this sAOP network were annotated with regulatory and ecotoxicology-relevant chemical lists. This network and the underlying chemical-endpoint-KE-AOP associations were subsequently used to generate undirected and directed AOP networks, all of which are made available through an interactive web platform. Overall, this study provides a novel approach to streamline the construction of ecotoxicologically-relevant AOP networks and offers an accessible platform to explore these networks and browse associations among chemicals, endpoints, KEs, and AOPs.

While this study aims to cover a broad list of chemicals, its coverage is limited by the chemicals included in the underlying databases. The chemical lists used to annotate the chemicals do not represent exhaustive lists of chemicals with ecotoxicological relevance. Further, certain KEs in AOP-Wiki describe general biological mechanisms, potentially inflating the number of associated chemicals that may not be relevant to specific toxicological mechanisms. The AOPs included in this study were not filtered by development or endorsement status, and their scientific validity was not independently assessed. Moreover, the mapped associations may originate from different species, experimental systems and exposure conditions, and do not necessarily represent a coherent mechanistic sequence. Because the screening involved manual review, it is subject to reviewer subjectivity and relies on reviewer domain expertise, which may introduce variability in the associations retained. In addition, manual curation limits the scalability of the approach to larger endpoint or chemical sets. The stressor-AOP associations were defined based on the positive evidence reported in ECOTOX and CTD, and therefore a missing association in the network denotes the absence of reported evidence rather than evidence of no effect. Finally, the quality of the predicted associations is inherently constrained by the coverage and quality of existing KE descriptions within the AOP-Wiki.

Nonetheless, this study provides a novel approach that can also be adopted for novel KEs to streamline the construction and exploration of AOP networks for chemicals not currently covered by the interactive platform. Importantly, the human-in-the-loop approach ensures that endpoint-KE associations are biologically relevant and not merely artifacts of semantic similarity. Notably, the constructed sAOP network extended the taxonomic applicability of several AOPs beyond their existing annotations in AOP-Wiki. It also identified additional AOP associations for chemicals in PlastChemDB and the marine contaminants list that were already annotated as prototypical stressors in AOP-Wiki. The interactive platform further allows selection of up to five chemicals at a time to construct larger, combined AOP networks, potentially enabling the study of shared mechanistic pathways and common KEs implicated in the toxicity of multiple stressors. In addition, the proposed approach is not static, and as the underlying databases, namely AOP-Wiki, ECOTOX, and CTD, are updated, the pipeline can be rerun to incorporate new endpoints, KEs, or chemicals without the need to redesign the approach.

Overall, this work demonstrates the potential of an AI-based approach with human-in-the-loop validation to systematically link ecotoxicological data to the AOP framework, to support mechanistic understanding of ecotoxicity for environmental health.

## Data availability statement

The data associated with this study are contained in the article, in Supporting Information files, or in the associated GitHub repository: https://github.com/asamallab/ECOPaNEx.

## Supporting Information

- Additional methodological details and figures, including results and screenshots of ECOPaNEx web interface (pdf)
- Details on the embedding models and their performance metrics, endpoint data, AOP and sAOP information, species information and taxonomic coverage, chemical details, and case study results associated with the study (XLSX)
- Code for the embedding model pipeline, along with the input files, the predicted endpoint-KE associations, and the manually verified associations (GitHub repository)

## Acknowledgements

Areejit Samal would like to acknowledge funding from the Department of Atomic Energy (DAE), Government of India via Apex project on Advanced Research and Education in Mathematical Sciences at IMSc [O.M. No. 2103/1/2025-R&D-II-DAE/IMSc/4885 dated 23.4.2026]. The funders have no role in study design, data collection, data analysis, manuscript preparation or decision to publish.

## Author contributions

**Shreyes Rajan Madgaonkar**: Conceptualization, Data Curation, Formal Analysis, Methodology, Software, Visualization, Writing - original draft, Writing - review and editing; **Nikhil Chivukula**: Conceptualization, Data Curation, Formal Analysis, Methodology, Software, Visualization, Writing - original draft, Writing - review and editing; **Jaisubasri Karthikeyan**: Conceptualization, Data Curation, Methodology, Software, Writing - original draft; **Harshini Thangavel**: Conceptualization, Data Curation, Methodology, Software, Writing - original draft; **Rohit Bharath Kumar**: Software; **Shrish Vashishth**: Data curation; **Marissa Kosnik**: Methodology, Formal Analysis, Writing - original draft, Writing - review and editing; **Areejit Samal**: Conceptualization, Supervision, Formal Analysis, Methodology, Writing - original draft, Writing - review and editing.

