## Supplementary material for "Human-in-the-loop AI approach for large-scale ecotoxicological expansion of adverse outcome pathways": Figure S

### for

* *Corresponding author:* asamal@imsc.res.in (A. Samal)

### Supporting Text

#### 1. Ecotoxicology-relevant endpoint curation

In this study, we relied on the ECOTOX Knowledgebase[1] (https://cfpub.epa.gov/ecotox/) and Comparative Toxicogenomics Database (CTD)[2] (https://ctdbase.org) to obtain ecotoxicologically-relevant endpoints associated with chemical exposures.

##### 1.1. Curation of endpoints from ECOTOX

ECOTOX is a comprehensive resource maintained by the US Environmental Protection Agency (US EPA) that consolidates ecotoxicity data for over 12000 chemicals across more than 13000 terrestrial and aquatic species from published literature, offering valuable insights into ecological impacts of these chemicals. We first downloaded the ECOTOX dataset files (released March 12, 2026) by selecting the ‘Download ASCII Data’ option on the ECOTOX website (https://cfpub.epa.gov/ecotox/). Based on previous studies, we used an in-house Python script to parse the ‘tests.txt’, ‘results.txt’, ‘chemicals.txt’, and ‘species.txt’ files to extract relevant data. ECOTOX curates the biological effects associated with the chemicals as ‘Effect’, the corresponding experimental endpoint measure as ‘Measurement’, and the effect trend as ‘Trend’. In this study, we treated the combination of measurement and trend as the ecotoxicology-relevant endpoints, resulting in 17517 unique ECOTOX endpoints (**Table S1**).

##### 1.2. Curation of endpoints from CTD

CTD is a comprehensive open access resource that links environmental chemicals to genes, phenotypes, and diseases to advance understanding of their health effects. We accessed the CTD March 2026 release and considered the following associations: (i) chemical-phenotype associations with literature evidence; (ii) chemical-disease associations with ‘marker/mechanism’ or ‘marker/mechanism|therapeutic’ evidence, excluding associations supported by ‘therapeutic’ evidence alone. CTD further provided associated organism information such as species name and NCBI taxonomy identifier for chemical-phenotype associations. It was observed that the phenotype terms associated with humans or rodents such as *Rattus norvegicus* and *Mus musculus*, were highly overrepresented with ten times more phenotypes than any other species. To keep the data focused on ecotoxicological relevance rather than human or rodent-specific endpoints, terms associated with humans and the two rodents were filtered out. For diseases, as no additional organism-specific annotations were provided, we considered all diseases. This process yielded 2649 phenotypes (**Table S2**) and 2661 diseases (**Table S3**).

#### 2. Compilation of AOPs from AOP-Wiki

Adverse Outcome Pathway (AOP) is a toxicological knowledge framework that captures the biological processes underlying stressor-induced toxicity.[3] In this framework, toxicity-related biological events, referred to as Key Events (KEs), are organized sequentially, beginning with the interaction of the stressor with a biological target, known as the Molecular Initiating Event (MIE), and culminating in an Adverse Outcome (AO).[3–6] The causal, directional relationships between these events are termed Key Event Relationships (KERs).[3–6] Importantly, AOPs are stressor-agnostic and modular, allowing reuse of the KEs and KERs as building blocks to construct other AOPs.[4] AOPs are developed globally and are deposited in the AOP-Wiki (https://aopwiki.org), which is the largest, publicly accessible repository hosted by the Society for the Advancement of Adverse Outcome Pathways (SAAOP) and hosts more than 500 AOPs. Each AOP is documented as KEs (including MIE and AO) and KERs, all supported by scientific evidence (https://aopwiki.org/handbooks/5). Therefore, in this study, we relied on AOP-Wiki to obtain the latest available AOPs.

First, we downloaded the XML file (released January 1, 2026) from the ‘Project Downloads’ page in AOP-Wiki (https://aopwiki.org/downloads) to obtain information on AOPs. Then, we parsed and extracted AOP-associated information, including the AOP identifier, AOP title, associated KEs (including MIEs and AOs) and KERs, linked stressors, the handbook version used to develop the AOP, OECD status, and biological applicability information such as taxonomy. Additionally, for each KE, we extracted information like KE title, KE identifier, level of biological organization, action name, object name, object identifiers, and process name, and information associated with KERs like upstream/downstream KEs, evidence for biological plausibility of KER, adjacency, and the extent of quantitative understanding of KER. This process resulted in data on 566 AOPs (**Table S4**), 1561 unique KEs (**Table S5**), and 3051 unique KERs (**Table S6**).

#### 3. Information retrieval pipeline

In this study, we propose an information retrieval (IR) framework to map the ecotoxicologically-relevant endpoints to KEs within AOP-Wiki. Briefly, we first converted each endpoint record into a short textual query by concatenating relevant fields. Next, these queries were encoded alongside a pre-indexed KE corpus from AOP-Wiki using embedding models, and cosine similarity scores were used to rank candidate KEs. The predictions that pass a defined confidence threshold are retained and evaluated using standard IR metrics. We also randomized labels to assess whether model performance depended on true endpoint-KE associations and not spurious patterns.[7] Finally, we analyze shared KE predictions across datasets to identify cross-dataset overlap.

##### 3.1. Compilation of endpoint-KE datasets from previous studies

First, we compiled endpoint-KE mappings from our previously published studies[8–12] for ECOTOX, CTD Phenotype, and CTD Disease-based endpoints. These endpoints were then overlapped with the curated ecotoxicologically-relevant endpoints to determine KEs associated with 557 ECOTOX endpoints, 102 CTD Phenotypes, and 125 CTD Diseases. These three datasets were used as “source datasets” to evaluate the performance of the embedding models and select models for predicting KE associations across all ecotoxicologically-relevant endpoints (**Table S8**).

##### 3.2. Information retrieval models

We relied on 12 pre-trained embedding models for the IR task, namely, bge-large-en-v1.5 (BGE), BioBERT-mnli-snli-scinli-scitail-mednli-stsb (BioBERT), BioLORD-2023 (BioLORD), e5-large-v2 (E5), gte-large (GTE), instructor-xl (Instructor-XL), jina-embeddings-v2-base-en (Jina), MedEmbed-large-v0.1 (MedEmbed), multi-qa-MiniLM-L6-cos-v1 (MiniLM), nomic-embed-text-v1 (NOMIC), PubMedBERT-mnli-snli-scinli-scitail-mednli-stsb (PubMedBERT), and scibert_scivocab_uncased (SciBERT) from Hugging Face (https://huggingface.co/). In addition, we used TF-IDF[13] as a retrieval baseline to compare the performance of the embedding models. Notably, BioBERT, BioLORD, PubMedBERT, SciBERT, and MedEmbed were trained specifically on biomedical data. **Table S7** provides additional details on these models.

##### 3.3. Construction of endpoint queries and the KE corpus

We constructed endpoint queries for CTD and ECOTOX endpoints based on relevant information in each database. For ECOTOX, queries were formed by concatenating three fields, namely, measurement description, measurement definition, and trend description separated by whitespace, producing a multi-phrase query that captures both the observed endpoint and its directional trend. For CTD Disease endpoints, the disease name alone constituted the query, as it directly names the biological condition being mapped. For CTD Phenotype endpoints, we used the phenotype name as the query. Further, for the KE corpus, textual descriptors associated with each KE, including KE titles, KE descriptions, and biological context fields, were aggregated into a single string, and the corpus was fixed prior to running any retrieval task.

##### 3.4. Comparison and evaluation of embedding models

The compiled source datasets were used to assess and compare different embedding models for the three different endpoint types. The embedding models and TF-IDF were then used to generate a ranked list of candidate KEs using cosine similarity between endpoint query and the embedded KE data vectors. A conservative threshold of 0.5 was applied across all models to retain high-confidence KE predictions above this threshold, and predictions below the threshold were excluded from further evaluation. Further, the retrieval cutoff was fixed at $k = 10$ after evaluating model performance at five k values (1, 3, 5, 7, and 10), as it was found to offer a favorable balance between coverage and ranking quality (**Tables S10-S12; Figures S1-S3**). To evaluate the model performance, metrics such as Mean Reciprocal Rank (MRR), Normalized Discounted Cumulative Gain (NDCG@k), Recall, Hit Rate, Precision, and Coverage were used for $k = 10$. MRR measures the reciprocal rank of the first correctly retrieved KE, averaged across queries,[14] NDCG@k evaluates the quality of the entire top-k rankings by applying logarithmic position discounting,[14,15] and Recall measures the fraction of ground-truth KEs successfully retrieved within the top-k list, assessing the completeness of retrieval. MRR, NDCG@k=10 and Recall were adopted as the evaluation metrics because, unlike the classification metrics such as accuracy or F1-score, they assess ranking behaviour across the entire output rather than at a single fixed decision boundary.

##### 3.5. Label randomization validation

To verify that model performance reflects genuine semantic associations rather than statistical artifacts of the label distribution such as structural regularities in the KE corpus or dataset imbalance, a label randomization experiment was conducted for each source dataset. In this procedure, the KE labels are randomly permuted across queries using the random permutation function from Numpy library (https://numpy.org/) of Python (https://www.python.org/), breaking all correspondence between queries and their true KE mappings while preserving the marginal label distribution. Then retrieval metrics are recomputed on the permuted labels and compared directly against the real model performance (**Table S13**).

##### 3.6. Selection of top-ranked models for prediction

To determine whether the observed differences in retrieval performance across the embedding models and TF-IDF were significant, we applied Friedman test followed by Nemenyi post-hoc test, separately for each source dataset. This non-parametric approach was selected because it does not assume normally distributed scores, which is suitable given that NDCG scores are bounded. For each source dataset, mean NDCG@k=10 was computed by subsampling 90% of the query set for 1000 bootstrap runs across all models to yield input data for the Friedman test (**Table S14**). The Friedman statistic tests the null hypothesis that all models produce equivalent rank distributions across the bootstrap resamples. Where the test indicated significant differences ($p < 0.05$), pairwise Nemenyi post-hoc tests were conducted for all model pairs, and a Nemenyi p-value $> 0.05$ was used to identify pairs that were not statistically distinguishable.

As Nemenyi p-values only describe pairwise relationships, we derived group-level rankings using two complementary approaches. First, we treated “not significantly different” pairs as edges in a graph and computed connected components, grouping any models linked through a chain of pairwise non-significant comparisons. Second, to avoid the transitivity artifact of connected components where two models can end up in the same group despite being individually significant from one another, simply because both are linked through a third model, we additionally computed maximal cliques, requiring that every pairwise comparison within a group be non-significant. Under this criterion, a model may belong to more than one group when its neighborhood of statistically indistinguishable models does not itself form a single clique. This allowed us to pool the set of models identified as statistically indistinguishable from the best performer (labeled as “Group A”) to construct a consensus prediction set for the unmapped endpoints from ECOTOX and CTD (**Table S15**).

For every unmapped ecotoxicologically-relevant endpoint query from ECOTOX, CTD Phenotype, and CTD Disease data, the top-10 KE predictions, from each Group A model(s) for the respective data, were pooled into the union of predicted KEs, and each KE was additionally tagged with the number of Group A models that independently recovered it, yielding a per-query agreement count that provides an empirical measure of how much consensus exists among the best-performing embedding approaches beyond the retrieval metrics. Further, these endpoint-KE associations were subjected to the similarity threshold of 0.5 to retain only high-confidence associations. These associations were then manually verified by three human reviewers for their biological relevance, and the associations passing the manual screening were used for subsequent analyses (**Table S16**). This step ensured that retained associations reflected true biological relationships rather than artifacts due to semantic similarity.

#### 4. Construction of stressor-AOP network

The stressor-AOP network links stressors to AOPs within AOP-Wiki, providing a holistic understanding of how stressors affect diverse biological processes.[9,16] Using the data on stressors associated with the ECOTOX and CTD endpoints mapped to at least one KE, we constructed a large-scale stressor-AOP network. To obtain high-confidence associations between the chemicals and AOPs, and to maintain consistent identifiers across datasets, we relied only on the chemicals that had Chemical Abstracts Service Registry Numbers (CASRNs) associated with them.

The links connecting chemicals and AOPs through mapped endpoint-KE associations were assessed based on two criteria: the coverage score and the level of relevance. The coverage score (CS) of a stressor-AOP link is defined as a real-valued number between 0 and 1 which is the ratio of the number of KEs within that AOP associated with the stressor to the total number of KEs within that AOP[17], and is denoted as the edge weight. The level of relevance is a qualitative score used to identify the relevance of a stressor-AOP association within the stressor-AOP network and is denoted as an edge attribute.[9] It provides a structural indication of how extensively the available evidence links a stressor to KEs within an AOP, based on their position and connectivity, rather than representing confidence in the underlying mechanistic association. It is a five-level criterion defined as follows:

- *Level 1*: The stressor is associated with at least one KE within an AOP, where the KE is neither MIE nor AO within that AOP
- *Level 2*: The stressor is associated with at least one AO within an AOP, but not associated with any MIE within that AOP
- *Level 3*: The stressor is associated with at least one MIE within an AOP, but not associated with any AO within that AOP
- *Level 4*: The stressor is associated with at least one MIE and one AO within an AOP
- *Level 5*: The stressor is associated with at least one MIE and one AO within an AOP, and there exists a directed path between the associated MIE and AO

**Table S17** contains all data on the stressor-AOP network constructed including the coverage score and relevance level for each stressor-AOP link.

#### 5. Computing taxonomic coverage of AOPs

In regulatory decision-making, particularly when assessing protection for untested species, the taxonomic domain of applicability of an AOP is essential.[18] In a previous study,[19] chemical-associated evidence was used to obtain species-level information, which was then used to infer novel taxonomic applicability for AOPs that previously lacked it. In this study, ECOTOX and CTD Phenotypes provide species information that can be used to infer novel taxonomic applicability. Each species in ECOTOX is assigned a unique species number, which is mapped to the corresponding NCBI taxonomy identifier and other taxonomic information. The ‘species.txt’ file provides this information, including kingdom, phylum, subphylum, superclass, class, order, family, genus, and species. Additionally, each species is assigned a broad species group in ECOTOX. Chemical-phenotype associations in CTD are annotated with corresponding organism information, such as the organism name and organism ID, which is the NCBI taxonomy identifier.

For the 7412 ECOTOX endpoints and 546 CTD phenotypes, we extracted species information from the corresponding chemical-endpoint and chemical-phenotype associations. Based on this, we identified 9876 unique species from ECOTOX and 224 unique species from CTD phenotypes. For species from CTD, we used the NCBI taxonomy identifier to retrieve corresponding species information from the ‘species.txt’ file. We observed that 51 of the 224 species were not covered in ECOTOX based on the NCBI taxonomy identifier. Because the ‘species.txt’ file was not fully annotated with NCBI taxonomy identifiers, we performed an additional check using species names. Upon further investigation, we found that 9 of these species, namely *Asteroidea* (7588), *Brachionus koreanus* (1199090), *Chironomus dilutus* (109233), *Corbicula fluminea* (45949), *Drosophila suzukii* (28584), *Macaca fascicularis* (9541), *Macaca mulatta* (9544), *Macaca radiata* (9548), and *Saimiri sciureus* (9521), were present in ECOTOX but lacked the corresponding NCBI taxonomy identifier, which we then added. Finally, 42 unique species were in CTD but not in ECOTOX, and we obtained the corresponding information from the NCBI Taxonomy browser (https://www.ncbi.nlm.nih.gov/datasets/taxonomy/browser/; last accessed on 12 October, 2026). We then manually grouped them into the species groups provided by ECOTOX. Through this extensive process, we identified 9950 unique species, which were categorized into 15 species groups, namely ‘Algae’, ‘Amphibians’, ‘Birds’, ‘Crustaceans’, ‘Fish’, ‘Flowers, Trees, Shrubs, Ferns’, ‘Fungi’, ‘Insects/Spiders’, ‘Mammals’, ‘Miscellaneous’, ‘Molluscs’, ‘Moss, Hornworts’, ‘Other Invertebrates’, ‘Reptiles’, and ‘Worms’ (**Table S18**).

Finally, to assess the potential taxonomic applicability of the AOPs, we obtained chemical-endpoint-species mappings from ECOTOX and CTD Phenotype associations. We then integrated these with existing endpoint-KE mappings using shared chemical-endpoint associations and inferred KE-species associations through shared endpoints. We computed the ratio of KEs annotated with a given species to the total number of KEs within an AOP, which we defined as the taxonomic coverage based on species (**Table S19**). This was done only for species with genus and species information available. Similarly, we computed taxonomic coverage based on species groups (**Table S20**). Together, these two measures quantify the extent to which the KEs within each AOP are supported by chemical-associated evidence for a given species or species group.

#### 6. Implementation of the web platform

To browse the ecotoxicologically-relevant mappings between chemicals, associated endpoints, mapped KEs, and corresponding AOPs and to visualize the stressor-AOP networks and streamline the construction of undirected and directed AOP networks for the stressors, an interactive web platform, ECOPaNEx (Ecotoxicology-relevant Chemical-associated Adverse Outcome Pathway Network Explorer), was developed. The web interface was implemented using PHP (http://php.net/), HTML, CSS, Bootstrap 5 (https://getbootstrap.com/docs/5.0/), and jQuery (https://jquery.com/). The platform was deployed on an Apache HTTP server (https://httpd.apache.org/) running on a Debian 9.4 operating system. The data was stored in a MariaDB (https://mariadb.org/) database and accessed via Structured Query Language (SQL) queries. Additional network visualizations throughout the platform were implemented using the Cytoscape.js JavaScript library (https://js.cytoscape.org/). The interactive platform is openly accessible at https://cb.imsc.res.in/ecopanex/.

(8) Chivukula, N.; Madgaonkar, S. R.; Ramesh, K.; Mangot, S.; Karthikeyan, P.; Marigoudar, S. R.; Sharma, K. V.; Samal, A. Network Toxicology Focused

Investigation on the Impacts of Inorganic Arsenic and Cadmium on Human and Ecosystem Health. *Environmental Toxicology and Chemistry* **2026**, *45* (2), 468–489. https://doi.org/10.1093/etojnl/vgaf277

### Supporting Figures

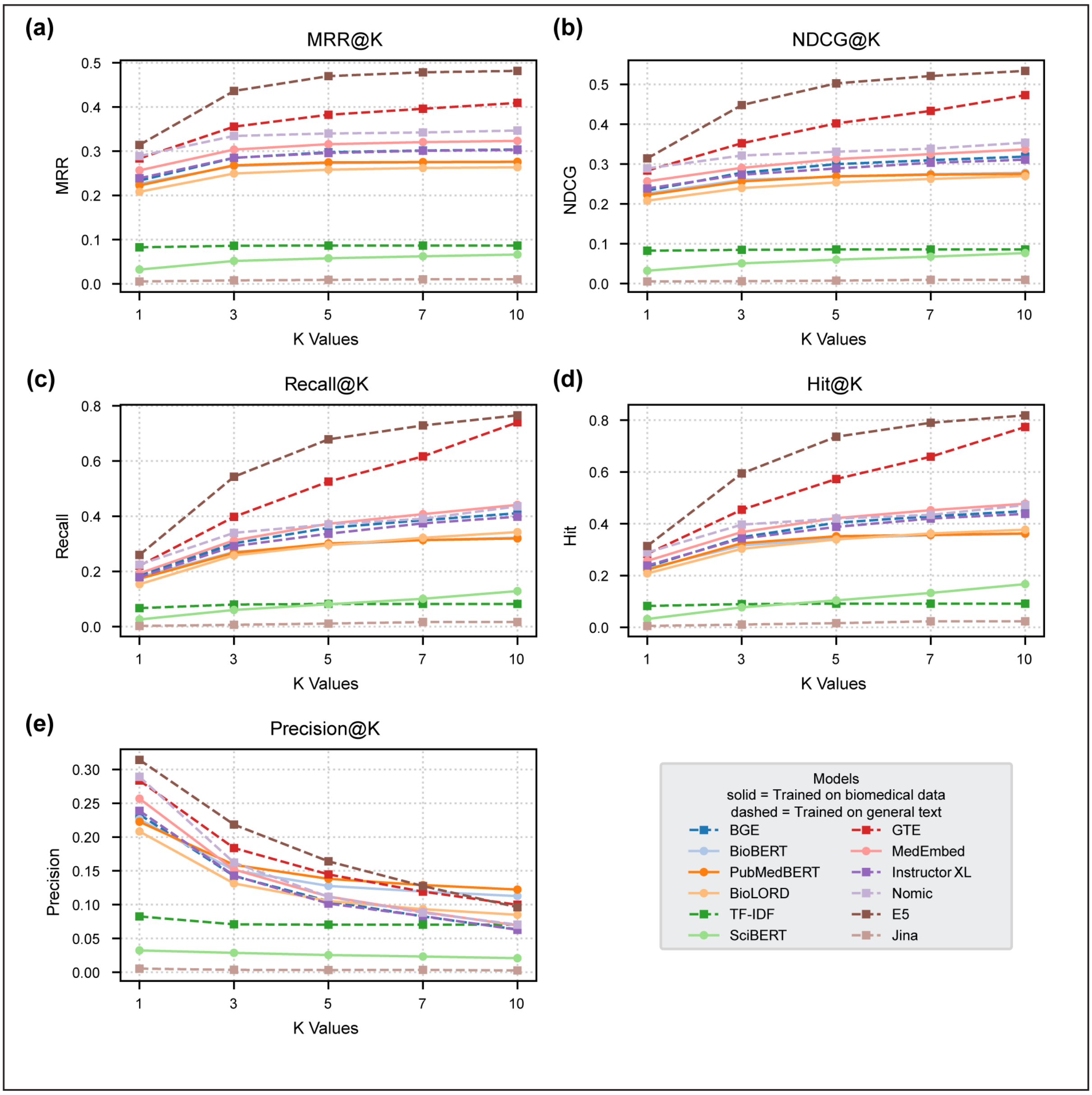


**Figure S1.** Retrieval performance trends across cutoff values (K) for ECOTOX endpoints: (a) Mean Reciprocal Rank (MRR@K), (b) Normalized Discounted Cumulative Gain (NDCG@K), (c) Recall@K, (d) Hit Rate (Hit@K), and (e) Precision@K, as a function of K, retrieved at a cosine similarity threshold of 0.5. Solid lines with circle markers denote biomedical models (BioBERT, BioLORD, MedEmbed, PubMedBERT, SciBERT), while dashed lines with square markers denote non-biomedical models (BGE, E5, GTE, Instructor XL, Nomic, Jina, TF-IDF).

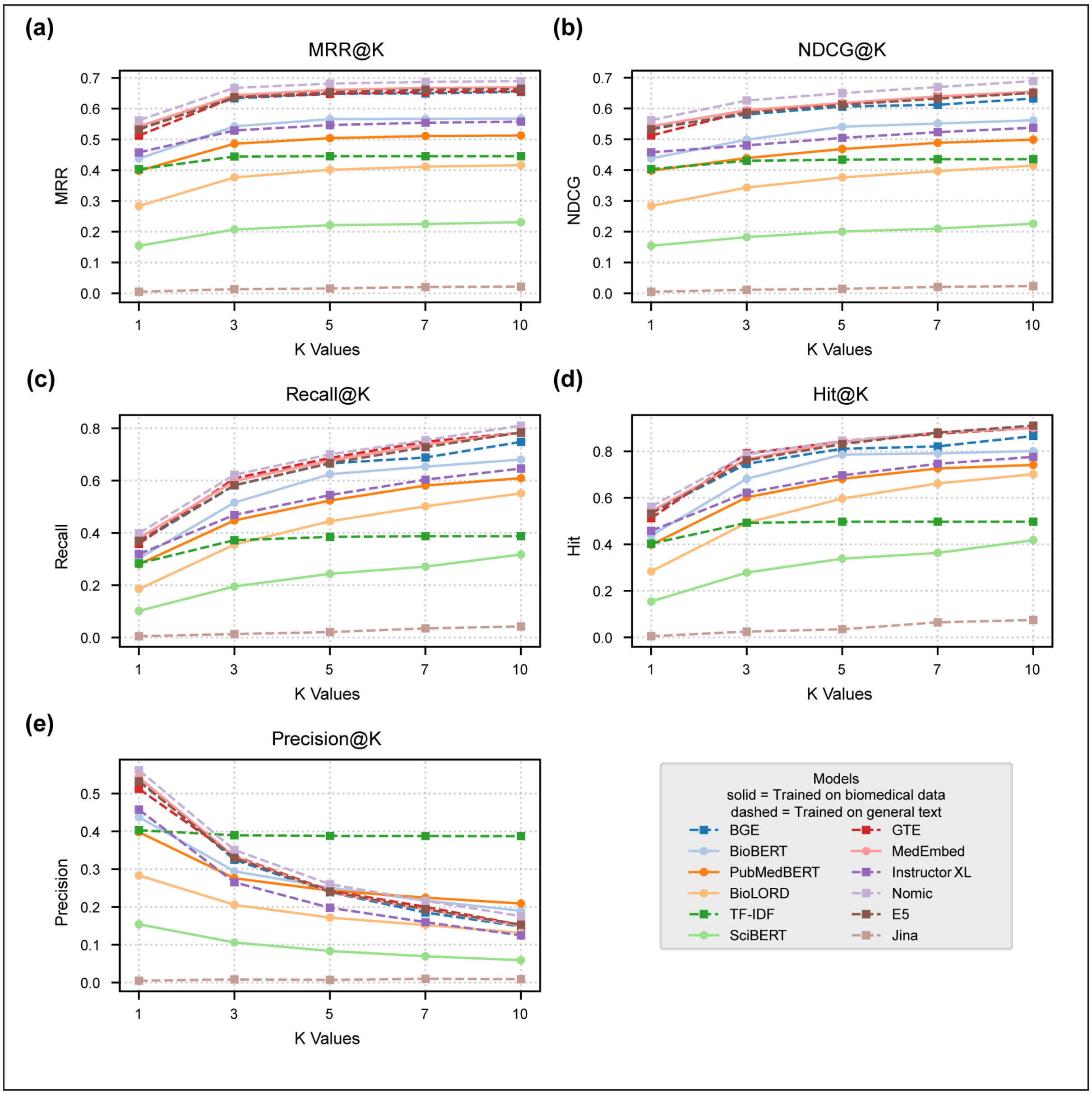


**Figure S2.** Retrieval performance trends across cutoff values (K) for CTD Phenotypes: (a) Mean Reciprocal Rank (MRR@K), (b) Normalized Discounted Cumulative Gain (NDCG@K), (c) Recall@K, (d) Hit Rate (Hit@K), and (e) Precision@K, as a function of K, retrieved at a cosine similarity threshold of 0.5. Solid lines with circle markers denote biomedical models (BioBERT, BioLORD, MedEmbed, PubMedBERT, SciBERT), while dashed lines with square markers denote non-biomedical models (BGE, E5, GTE, Instructor XL, Nomic, Jina, TF-IDF).

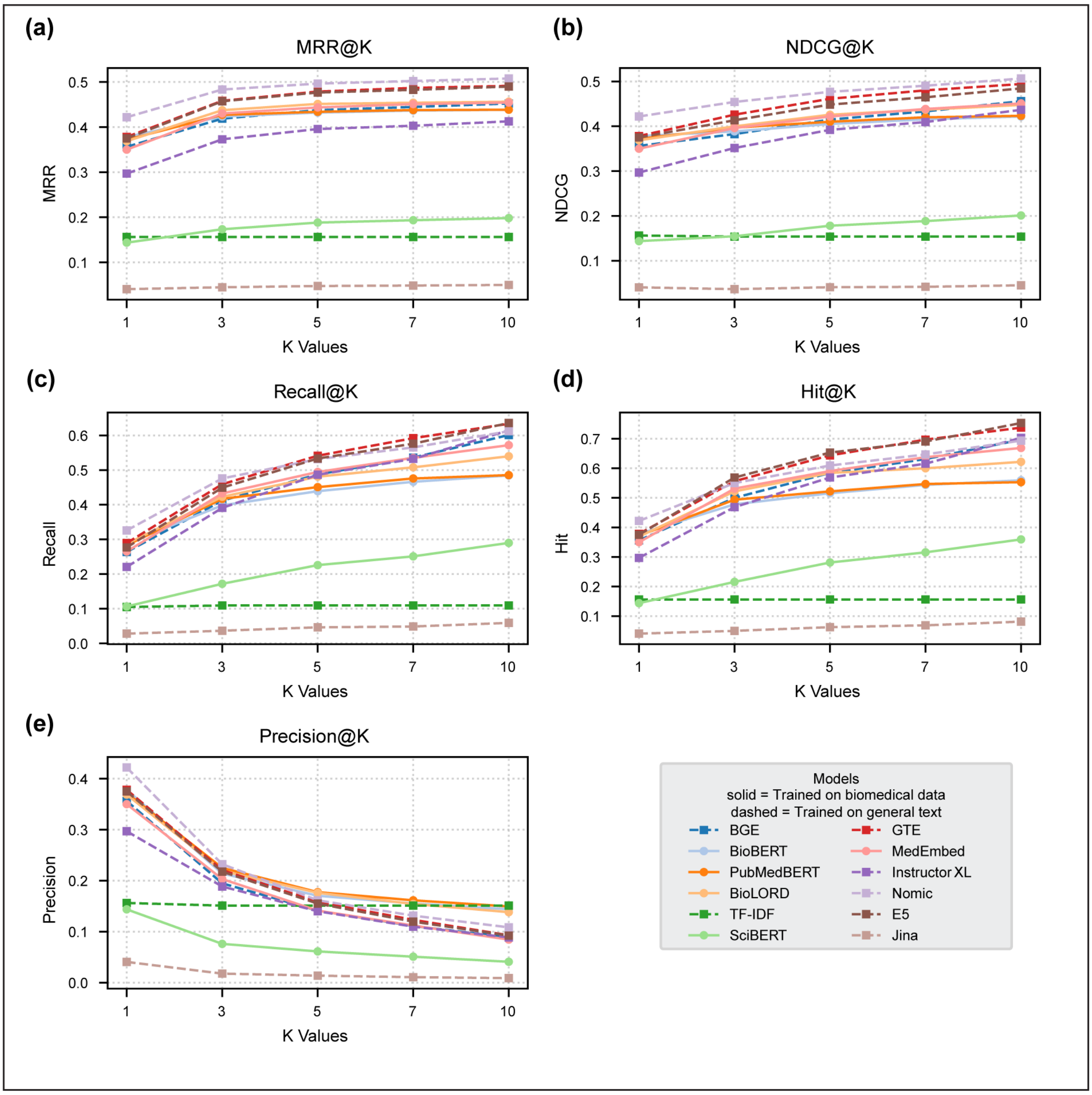


**Figure S3.** Retrieval performance trends across cutoff values (K) for CTD Diseases: (a) Mean Reciprocal Rank (MRR@K), (b) Normalized Discounted Cumulative Gain (NDCG@K), (c) Recall@K, (d) Hit Rate (Hit@K), and (e) Precision@K, as a function of K, retrieved at a cosine similarity threshold of 0.5. Solid lines with circle markers denote biomedical models (BioBERT, BioLORD, MedEmbed, PubMedBERT, SciBERT), while dashed lines with square markers denote non-biomedical models (BGE, E5, GTE, Instructor XL, Nomic, Jina, TF-IDF).

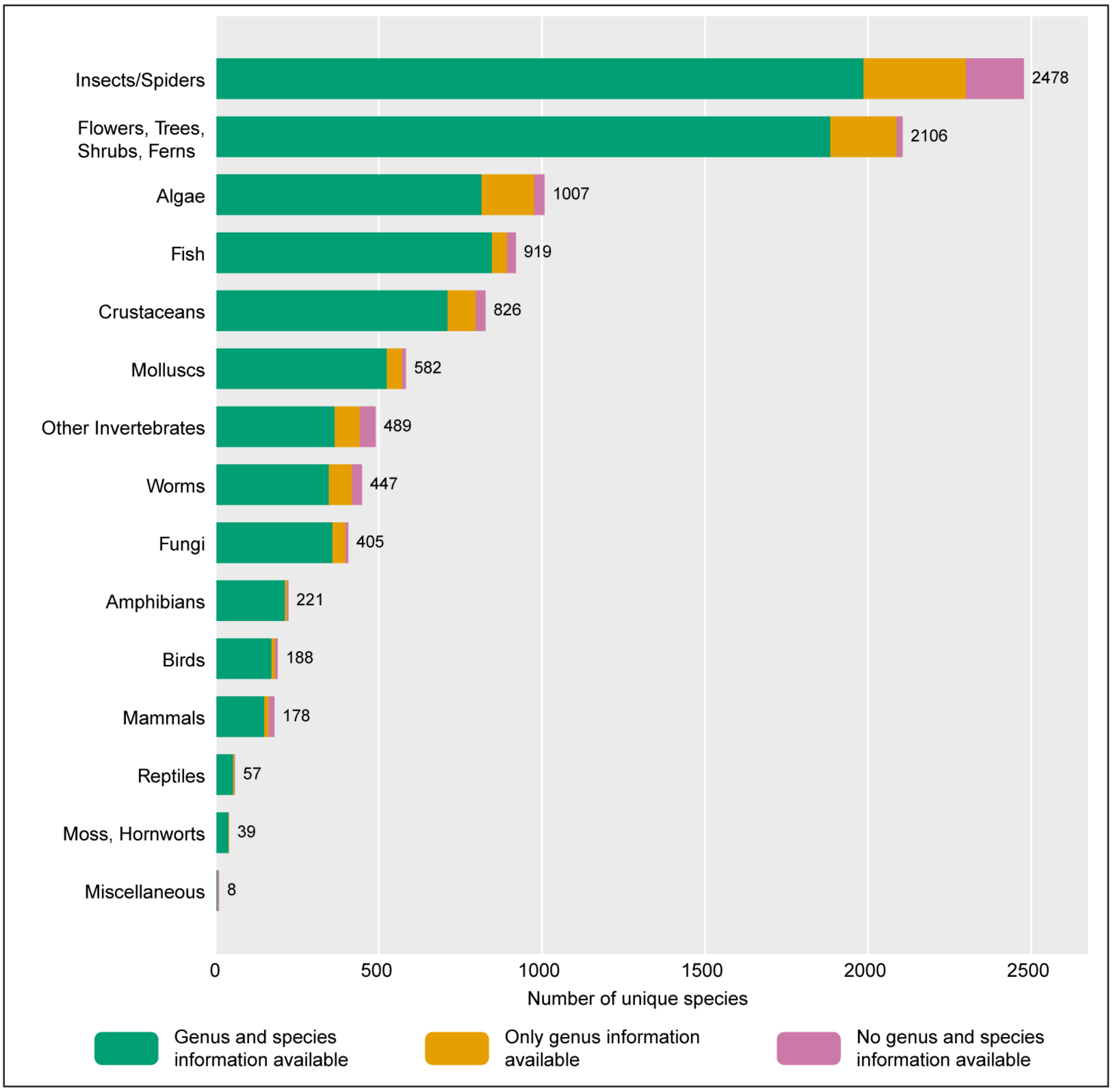


**Figure S4**. Bar plot depicting the distribution of 9950 species across 15 species groups. Species in each group are further classified by the availability of genus and species information.

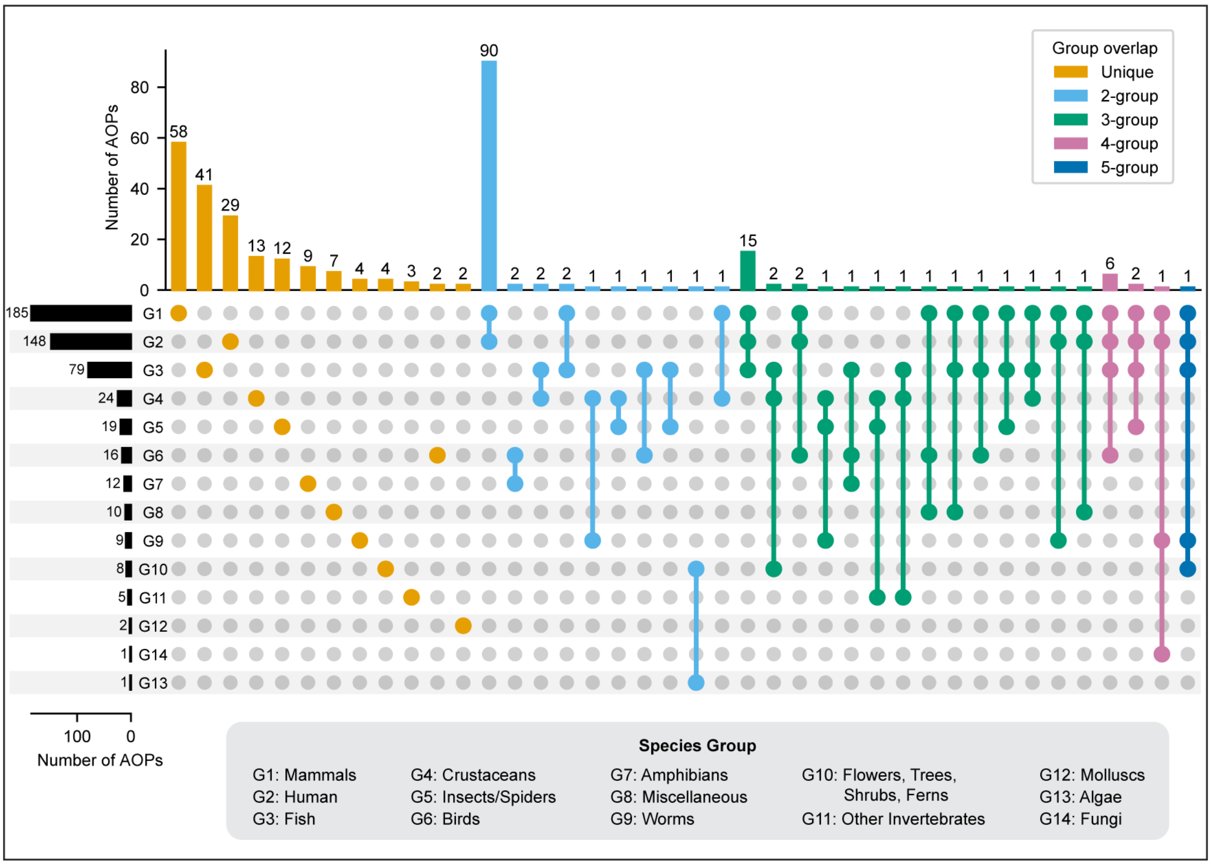


**Figure S5**. UpSet plot of 326 unique AOPs shared across species groups (G1 to G14) present in AOP-Wiki. Horizontal bars show the total AOPs per group, and vertical bars show the AOPs in each exclusive overlap, ordered by number of groups and then by size. Colors indicate the number of groups in the intersection.

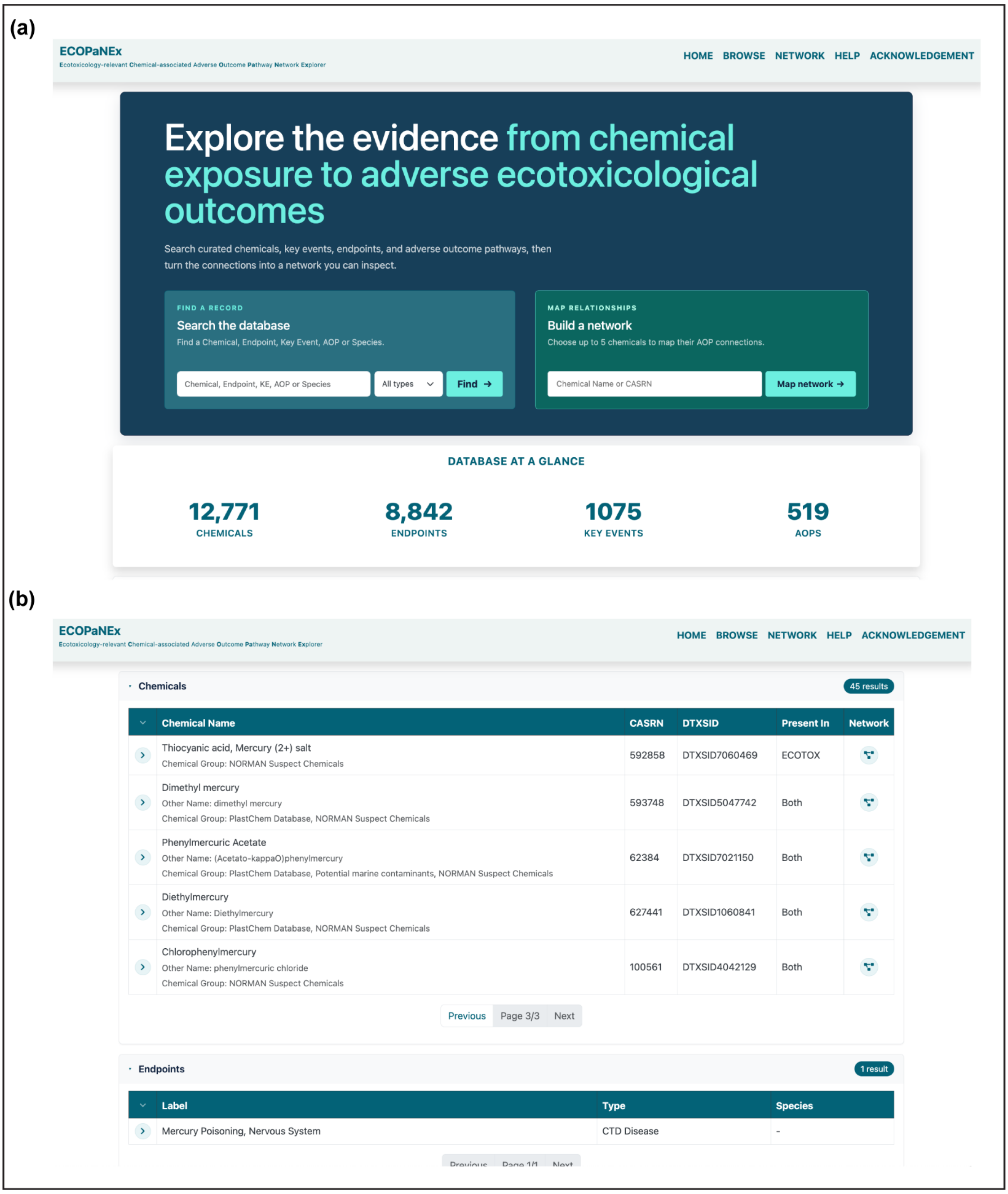


Chemicals (45 results)

| Chemical Name | CASRN | DTXSID | Present In | Network |
| --- | --- | --- | --- | --- |
| Thiocyanic acid, Mercury (2+) salt<br>Chemical Group: NORMAN Suspect Chemicals | 592858 | DTXSID7060469 | ECOTOX | |
| Dimethyl mercury<br>Other Name: dimethyl mercury<br>Chemical Group: PlastChem Database, NORMAN Suspect Chemicals | 593748 | DTXSID5047742 | Both | |
| Phenylmercuric Acetate<br>Other Name: (Acetato-kappaO)phenylmercury<br>Chemical Group: PlastChem Database, Potential marine contaminants, NORMAN Suspect Chemicals | 62384 | DTXSID7021150 | Both | |
| Diethylmercury<br>Other Name: Diethylmercury<br>Chemical Group: PlastChem Database, NORMAN Suspect Chemicals | 627441 | DTXSID1060841 | Both | |
| Chlorophenylmercury<br>Other Name: phenylmercuric chloride<br>Chemical Group: NORMAN Suspect Chemicals | 100561 | DTXSID4042129 | Both | |

Previous Page 3/3 Next

Endpoints (1 result)

| Label | Type | Species |
| --- | --- | --- |
| Mercury Poisoning, Nervous System | CTD Disease | - |

Previous Page 1/1 Next

**Figure S6.** Web interface of ECOPaNEx. (a) Home page with search options for querying the database. (b) Results page displayed after a search performed.

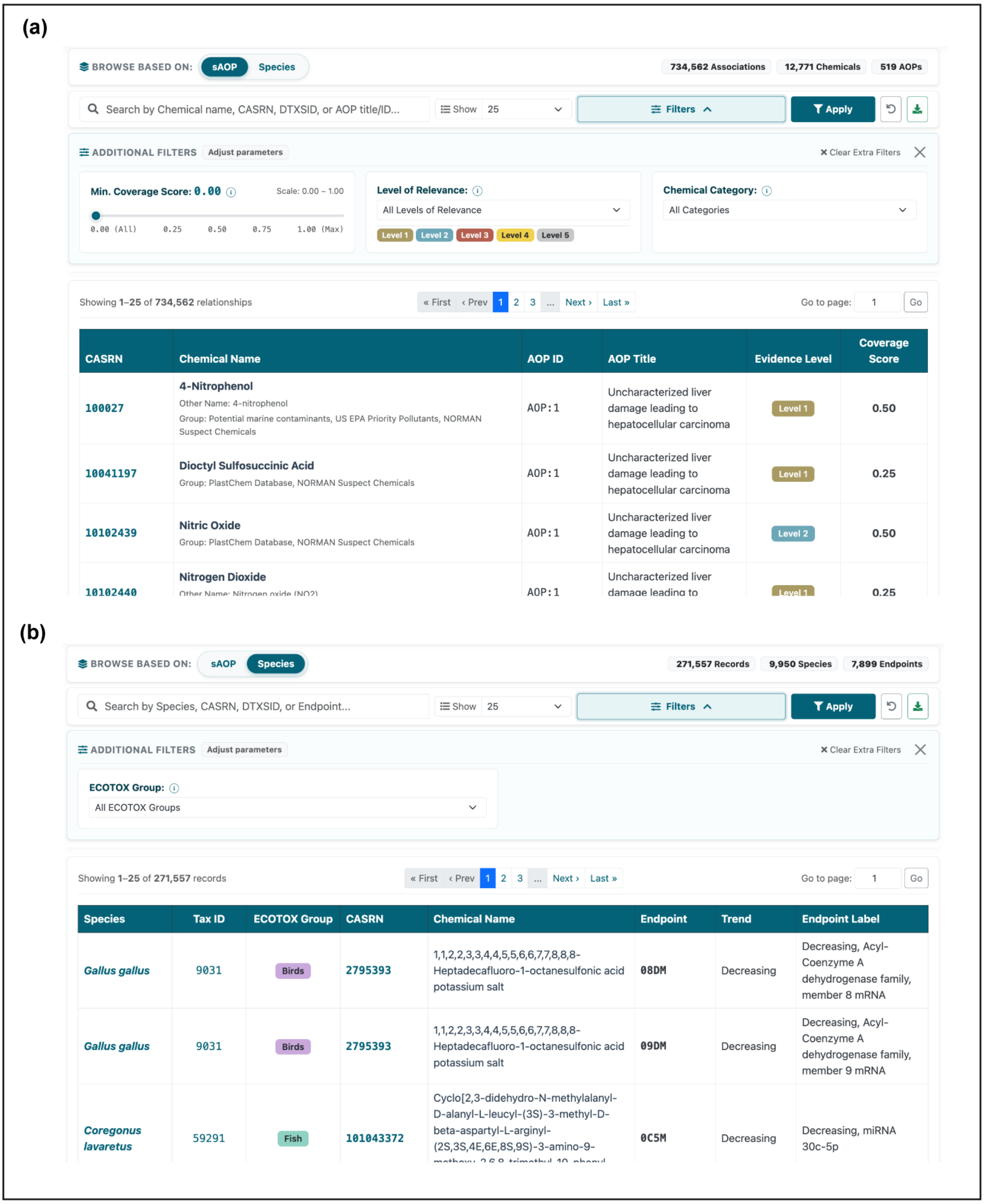


| CASRN | Chemical Name | AOP ID | AOP Title | Evidence Level | Coverage Score |
|---|---|---|---|---|---|
| 100027 | **4-Nitrophenol**<br>Other Name: 4-nitrophenol<br>Group: Potential marine contaminants, US EPA Priority Pollutants, NORMAN Suspect Chemicals | AOP:1 | Uncharacterized liver damage leading to hepatocellular carcinoma | Level 1 | 0.50 |
| 10041197 | **Dioctyl Sulfosuccinic Acid**<br>Group: PlastChem Database, NORMAN Suspect Chemicals | AOP:1 | Uncharacterized liver damage leading to hepatocellular carcinoma | Level 1 | 0.25 |
| 10102439 | **Nitric Oxide**<br>Group: PlastChem Database, NORMAN Suspect Chemicals | AOP:1 | Uncharacterized liver damage leading to hepatocellular carcinoma | Level 2 | 0.50 |
| 10102440 | **Nitrogen Dioxide**<br>Other Name: Nitrogen oxide (NO2) | AOP:1 | Uncharacterized liver damage leading to | Level 1 | 0.25 |



| Species | Tax ID | ECOTOX Group | CASRN | Chemical Name | Endpoint | Trend | Endpoint Label |
|---|---|---|---|---|---|---|---|
| *Gallus gallus* | 9031 | Birds | 2795393 | 1,1,2,2,3,3,4,4,5,5,6,6,7,7,8,8,8-Heptadecafluoro-1-octanesulfonic acid potassium salt | 08DM | Decreasing | Decreasing, Acyl-Coenzyme A dehydrogenase family, member 8 mRNA |
| *Gallus gallus* | 9031 | Birds | 2795393 | 1,1,2,2,3,3,4,4,5,5,6,6,7,7,8,8,8-Heptadecafluoro-1-octanesulfonic acid potassium salt | 09DM | Decreasing | Decreasing, Acyl-Coenzyme A dehydrogenase family, member 9 mRNA |
| *Coregonus lavaretus* | 59291 | Fish | 101043372 | Cyclo[2,3-didehydro-N-methylalanyl-D-alanyl-L-leucyl-(3S)-3-methyl-D-beta-aspartyl-L-arginyl-(2S,3S,4E,6E,8S,9S)-3-amino-9-methoxy-2,6,8-trimethyl-10-phenyl- | 0C5M | Decreasing | Decreasing, miRNA 30c-5p |

**Figure S7.** Browse options in the web interface of ECOPaNEx. (a) Browse based on the stressor-AOP network associations. (B) Browse based on species associated with the chemical-endpoint pairs.

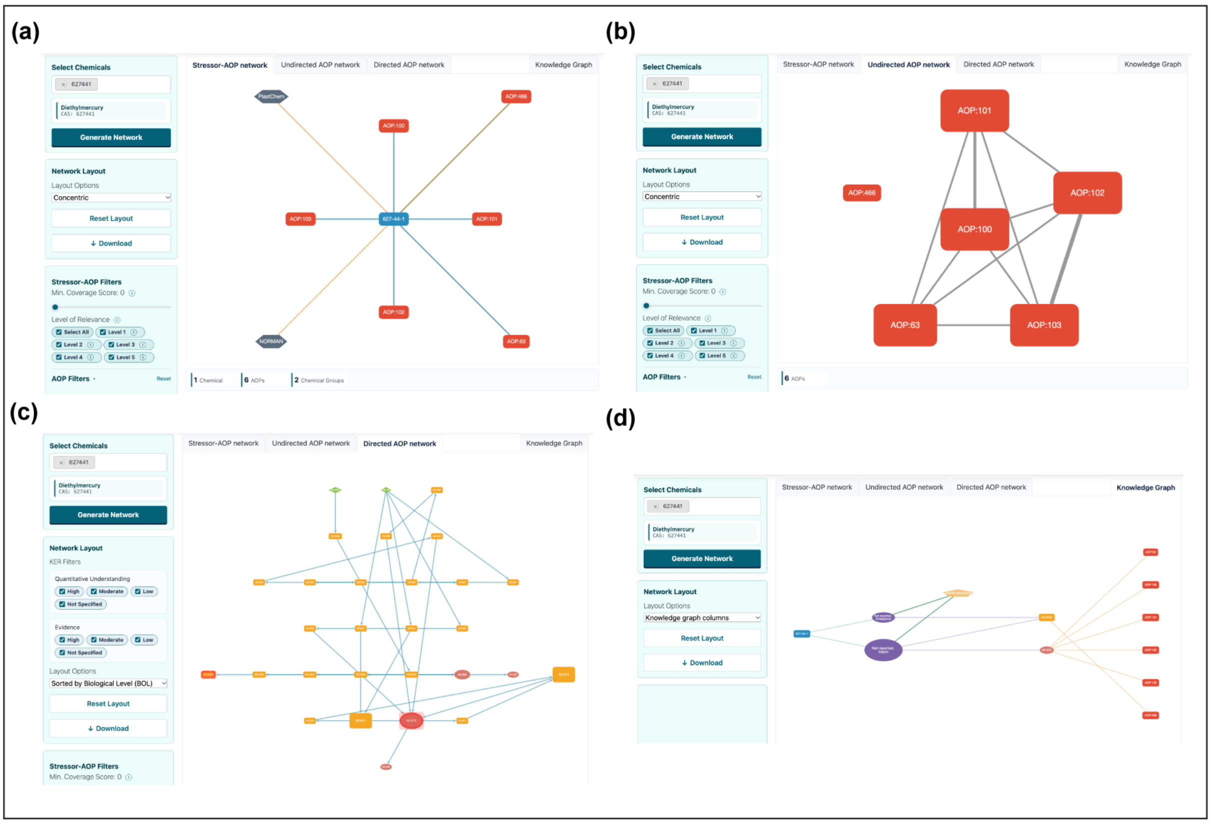


**Figure S8.** Network viewer in the web interface of ECOPaNEx. (a) Chemical-AOP associations. (b) Undirected AOP network. (c) Directed AOP network. (d) Knowledge graph representation of chemical-endpoint-KE-AOP associations, with endpoints further linked to species data.
